# HRF-4467, A Highly Potent and Broadly Active Second-Generation HIV-1 Maturation Inhibitor

**DOI:** 10.64898/2026.12.11.773345

**Authors:** Sherimay D. Ablan, Kiran Kumar, Emiko Urano, Justin A. Kaplan, Nishani Kuruppu, Anneliese Norris, Theodore J. Nitz, David E. Martin, Ratnakar K Reddy, Vittal V.S. Kurishetty, Jayaprakash Naryana Kolla, B Parthasaradhi Reddy, Sravan Kumar K. Reddy, Bhaskar K. Reddy, David Kripadanam, Panduranga A. Reddy, Roman Zadorozhnyi, Caitlin M. Quinn, Carol Lackman-Smith, Junzhong Peng, Christine Raney, Susan M. Schader, Timothy N. Porter, Angela M. Gronenborn, Owen Pornillos, Barbie Ganser-Pornillos, Tatyana Polenova, Carl T. Wild, Eric O. Freed

**Author notes:** T.P.: Department of Chemistry, University of California, Berkeley, Berkeley, CA, 94720, USA.

## Abstract

HIV-1 assembly is driven by the viral Gag precursor protein. Concomitant with particle release from the infected cell, the viral protease cleaves Gag at a number of sites, leading to virion maturation. HIV-1 maturation inhibitors (MIs) block virus infectivity by binding a central channel within a six-helix bundle in the immature Gag lattice to prevent the cleavage of the capsid-spacer peptide 1 (CA-SP1) Gag processing intermediate to mature CA. Proof-of-concept for clinical efficacy of MIs was established with the first-in-class maturation inhibitor bevirimat (BVM). However, amino acid polymorphisms in SP1 reduced the susceptibility of HIV-1 to BVM both in vitro and in clinical trial participants. Efforts have thus been focused on developing second-generation MIs that are active against a broad range of HIV-1 isolates including those containing SP1 polymorphisms. Several hundred BVM analogs were synthesized by modifying BVM at three positions: carbon (C)-3, C-19, and C-28, leading to the discovery of HRF-4467. Here we report the antiviral activity of HRF-4467 in biochemical CA-SP1 processing assays, single-cycle and multi-round HIV-1 infectivity assays using the prototypic subtype B strain NL4-3, mutant forms containing CA-SP1 region mutations, and a multi-subtype panel of HIV-1 isolates. As a basis for comparison, we also included BVM and two previously reported second-generation MIs, GSK-2838232 and BMS-955176 (also known as GSK-3532795) in the analysis. HRF-4467 demonstrated highly potent antiviral activity against a broad range of HIV-1 isolates with activity markedly superior to that of BVM. To gain insights into the structural correlates of MI activity, magic-angle-spinning solid-state NMR spectroscopy analysis was conducted to define the structural consequences of HRF-4467 binding to the CA-SP1 six-helix bundle. Taken together, our efforts advance the development of a candidate MI and provide mechanistic insights into the determinants of MI antiviral potency and resistance.

## INTRODUCTION

Antiretroviral therapy (ART) has been highly effective in transforming HIV-1 infection into a manageable, chronic condition. Current ART primarily targets the activity of the viral enzymes protease (PR), reverse transcriptase (RT), and integrase (IN). Approved drugs that target virus entry are also available, and the newly approved drug lenacapavir (LEN) targets Gag and the viral capsid at several steps in the virus replication cycle. Despite the transformative impact of ART in treating people with HIV (PWH), current ART regimens suppress HIV-1 replication but do not eliminate the virus. In the absence of an effective cure strategy, antiretroviral drugs must be administered on a life-long basis. Long-term ART, combined with inconsistent adherence, increases the risk of drug resistance. Resistance to ART, including transmitted drug resistance, is increasing in many parts of the world (https://www.who.int/news-room/fact-sheets/detail/hiv-drug-resistance). Consequently, there is a critical need to identify and develop inhibitors with novel targets in the HIV replication cycle that can complement or supersede existing therapeutic regimens and enhance long-term control of HIV-1 infection.

The assembly of HIV-1 virus particles is driven primarily by the Gag precursor protein, which, after its synthesis in the cytosol of the infected cell, traffics to the inner leaflet of the plasma membrane where it assembles into an immature Gag lattice that encapsidates the viral genomic RNA and incorporates the viral envelope (Env) glycoproteins [for review, see (1)].The Gag precursor comprises several structural and functional domains, each of which has a distinct function during particle assembly and release. These domains include matrix (MA), capsid (CA), nucleocapsid (NC), and p6. Two small spacer peptides – SP1 and SP2 – flank the NC domain in the Gag precursor. The GagPol precursor, which contains the domains for the viral enzymes PR, RT, and IN, is expressed at lower levels relative to Gag and brings the viral enzymes into the virion by coassembling with the Gag lattice. Concomitant with virus particle budding and release, PR is activated and cleaves a number of sites in Gag and GagPol to generate the mature Gag and Pol proteins. This processing occurs as a tightly orchestrated series of proteolytic events, the last step of which is the removal of SP1 from the C-terminus of CA. PR-mediated Gag and GagPol cleavage triggers maturation, a structural and morphological transformation of the newly released virion that culminates in the formation of the condensed conical core. The core contains an outer shell of CA protein assembled into a closed lattice made up of ∼250 CA hexamers and 12 CA pentamers. The capsid protects the viral genomic RNA during reverse transcription and directs the nuclear import of the viral core during the early stages of virus replication [for review, see (2)]. The formation and integrity of the capsid are thus essential for productive HIV-1 replication.

HIV-1 maturation is a well-validated target for ART, as demonstrated by the success of PR inhibitors (PIs) in treating PWH. Maturation inhibitors (MIs) are an investigational class of antiretroviral drug candidates that also target maturation but via a mechanism distinct from that of PIs (3). Early studies with the first-in-class MI bevirimat (BVM, initially known as PA-457) showed that it specifically blocks the final cleavage event in the Gag processing cascade – the liberation of SP1 from CA – resulting in the formation of virus particles with aberrant morphology and reduced infectivity (4, 5). Selection experiments demonstrated that HIV-1 can become resistant to BVM by acquiring mutations around the CA-SP1 cleavage sequence, consistent with this region of Gag being the binding site for the inhibitor (4, 6). A second, structurally distinct MI, PF-46396 (7), also gave rise to mutations flanking the CA-SP1 cleavage site, suggesting that BVM and PF-46396 possess similar binding sites and mechanisms of action (8).

Structural studies demonstrated that the CA-SP1 cleavage site lies within a six-helix bundle spanning the junction between CA and SP1(1, 3, 9–12). This six-helix bundle, which acts as a switch between assembly and maturation, contains a central channel that is the binding site for MIs (13–16). Because the CA-SP1 cleavage site is sequestered inside the six-helix bundle, some unfolding of the bundle is necessary for CA-SP1 processing. MI binding stabilizes the six-helix bundle, resulting in a CA-SP1 processing defect and impaired maturation. The polyanionic host cell metabolite inositol hexakisphosphate (IP6) also binds inside the six-helix bundle, helping to neutralize two electropositive rings inside the bundle and promote assembly of the immature Gag lattice (1, 3, 17–24). The inhibition of CA-SP1 cleavage induced by MI binding to the CA-SP1 six-helix bundle blocks the formation of the conical core after particle release, thereby severely compromising virion infectivity (1).

Clinical trials in PWH demonstrated that BVM was safe and effective in reducing viral loads in ∼50% of trial participants (25, 26). However, amino acid sequence polymorphisms near the CA-SP1 cleavage site – in particular in a Gln-Val-Thr (QVT) motif spanning SP1 residues 6-8 – were shown to be associated with reduced susceptibility to BVM both in vitro and in clinical trial participants (27, 28). These findings highlighted the sensitivity of MI activity to sequence variation near the CA-SP1 junction and underscored the need for next-generation compounds. Over the past decade, we have described the synthesis of BVM analogs that exhibit enhanced potency relative to BVM and broader activity against CA and SP1 polymorphs (29, 30). Other groups have also reported second-generation BVM analogs, including BMS-955176 (also known as GSK-3532795) (31–34); GSK-2838232 (35–38); GSK-2578999 (39); VH-3739937 (40, 41), and others (42–45).

Here we describe the synthesis and antiviral activity of a BVM analog HRF-4467 and report preliminary structural analysis by magic angle spinning solid state nuclear magnetic resonance spectroscopy (MAS NMR), providing structural insights into the mechanisms of antiviral potency and drug resistance.

## RESULTS

### Synthesis of HRF-4467

To improve the antiviral potency of BVM and increase its breadth of activity against virus isolates bearing CA-SP1 polymorphisms, we synthesized several hundred BVM analogs and evaluated their ability to block CA-SP1 processing and disrupt HIV-1 infectivity. This effort led to the discovery of HRF-4467. The synthetic route of HRF-4467 is described in the supplemental Materials and Methods. This compound contains modifications at three positions around the BVM scaffold: carbon 3 (C-3), C-19, and C-28 (**Fig. 1**).

**Figure 1.**
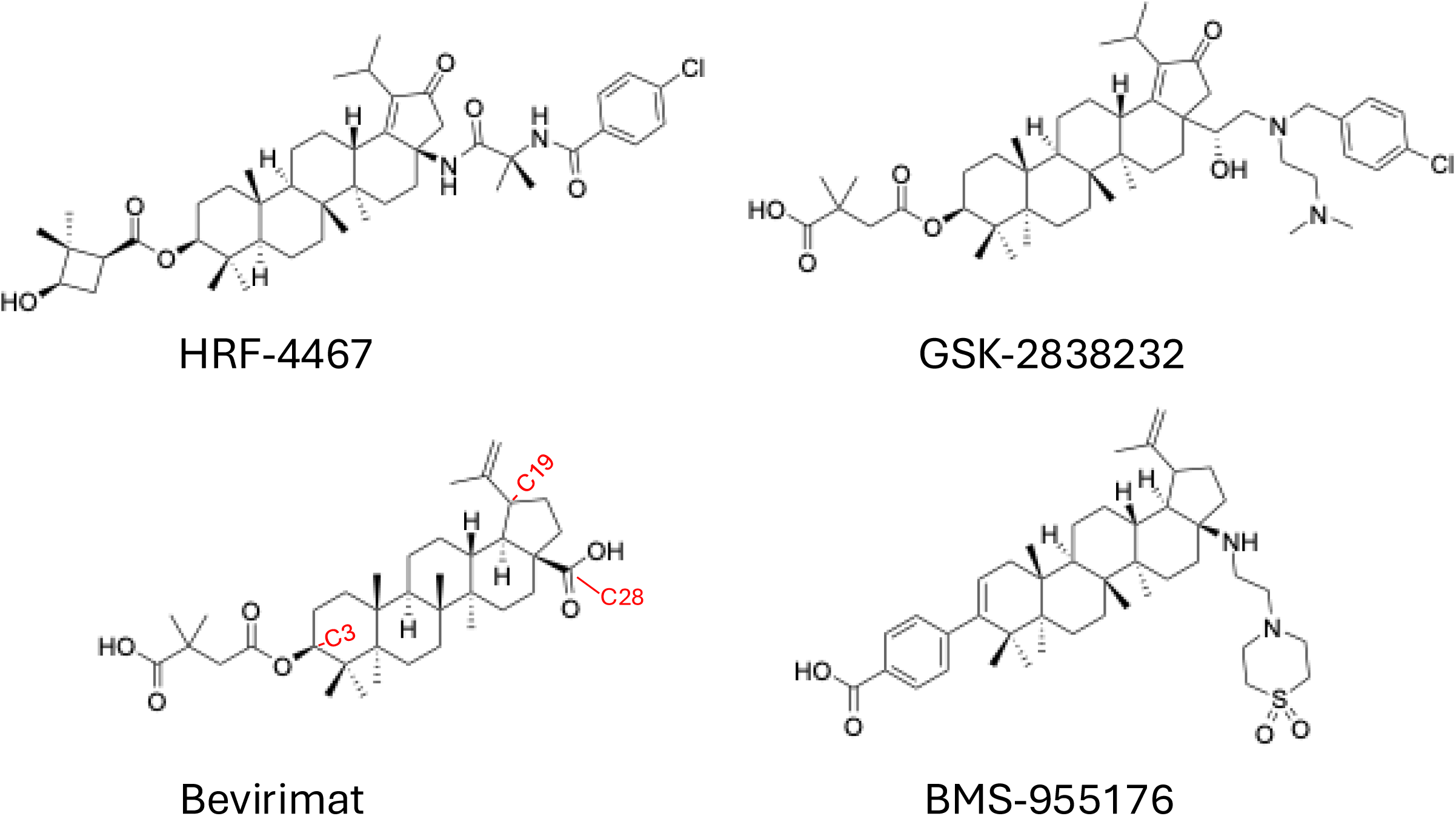
Structure of MIs tested in this study. Carbon 3 (C3), C19 and C28 are labeled in red.

### Inhibition of CA-SP1 processing by HRF-4467

To assess the ability of HRF-4467 to disrupt CA-SP1 processing relative to the parent compound BVM, 293T cells were transfected with the HIV-1 molecular clone pNL4-3 and cultured for 24 h in the absence or presence of MI. Cells were metabolically labeled with [^35^S]Met/Cys for 2 h, and the radiolabeled virus-associated proteins were harvested by ultracentrifugation and analyzed directly by SDS-PAGE. Inhibition of CA-SP1 cleavage was quantified as the percentage of CA-SP1 relative to the total CA-SP1 plus CA. In this analysis, we tested BVM and HRF-4467 and two additional second-generation MIs: GSK-2838232 and BMS-955176 (also known as GSK-3532795). In the presence of BVM, WT virus showed dose-dependent accumulation of CA-SP1, reaching ∼10%, 15%, and 40% at 1, 10, and 100 nM BVM concentrations, respectively (**Fig. 2A, WT; Fig. S1A**). HRF-4467 and the other two second-generation MIs displayed increased potency in preventing WT CA-SP1 processing relative to BVM.

**Figure 2.**
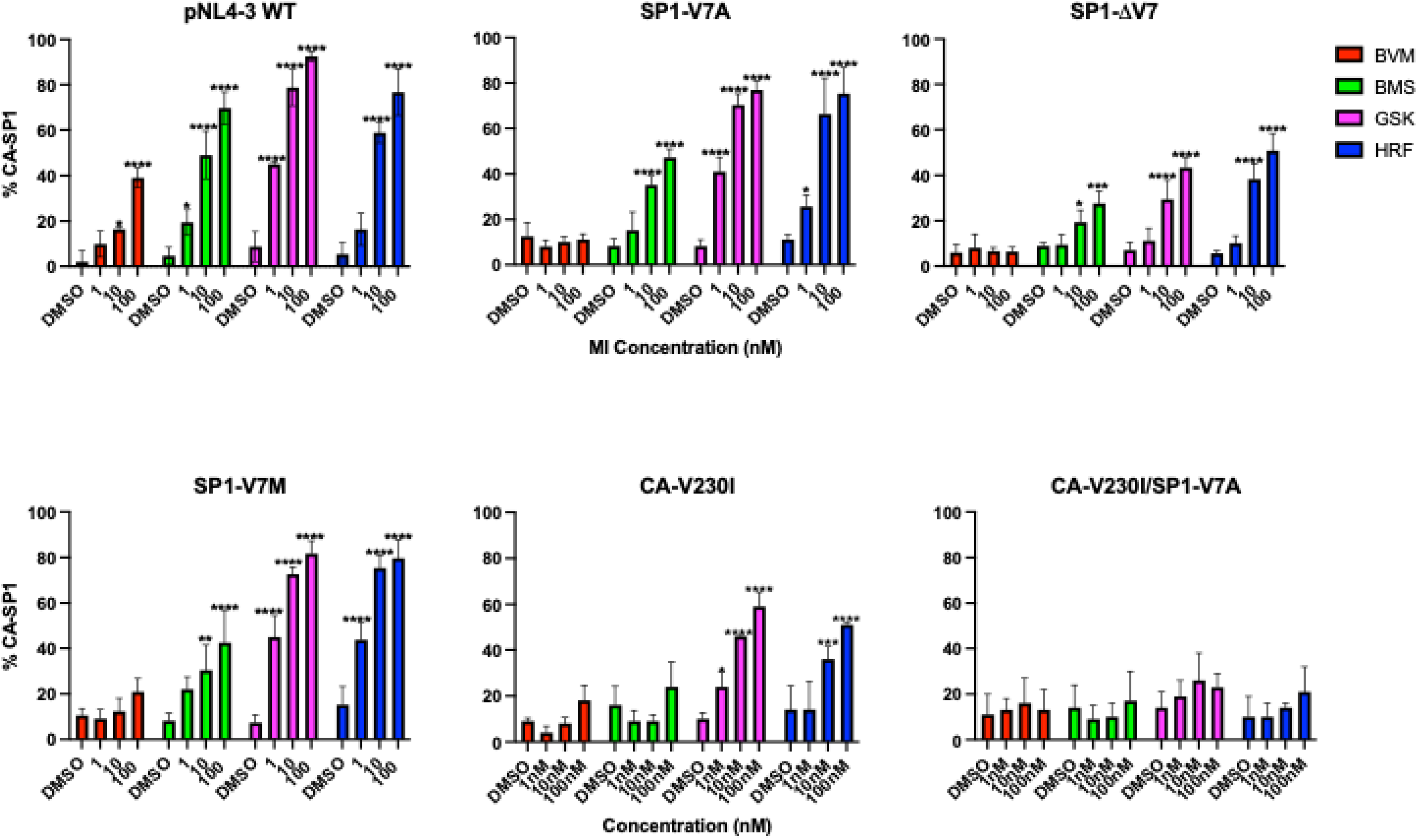
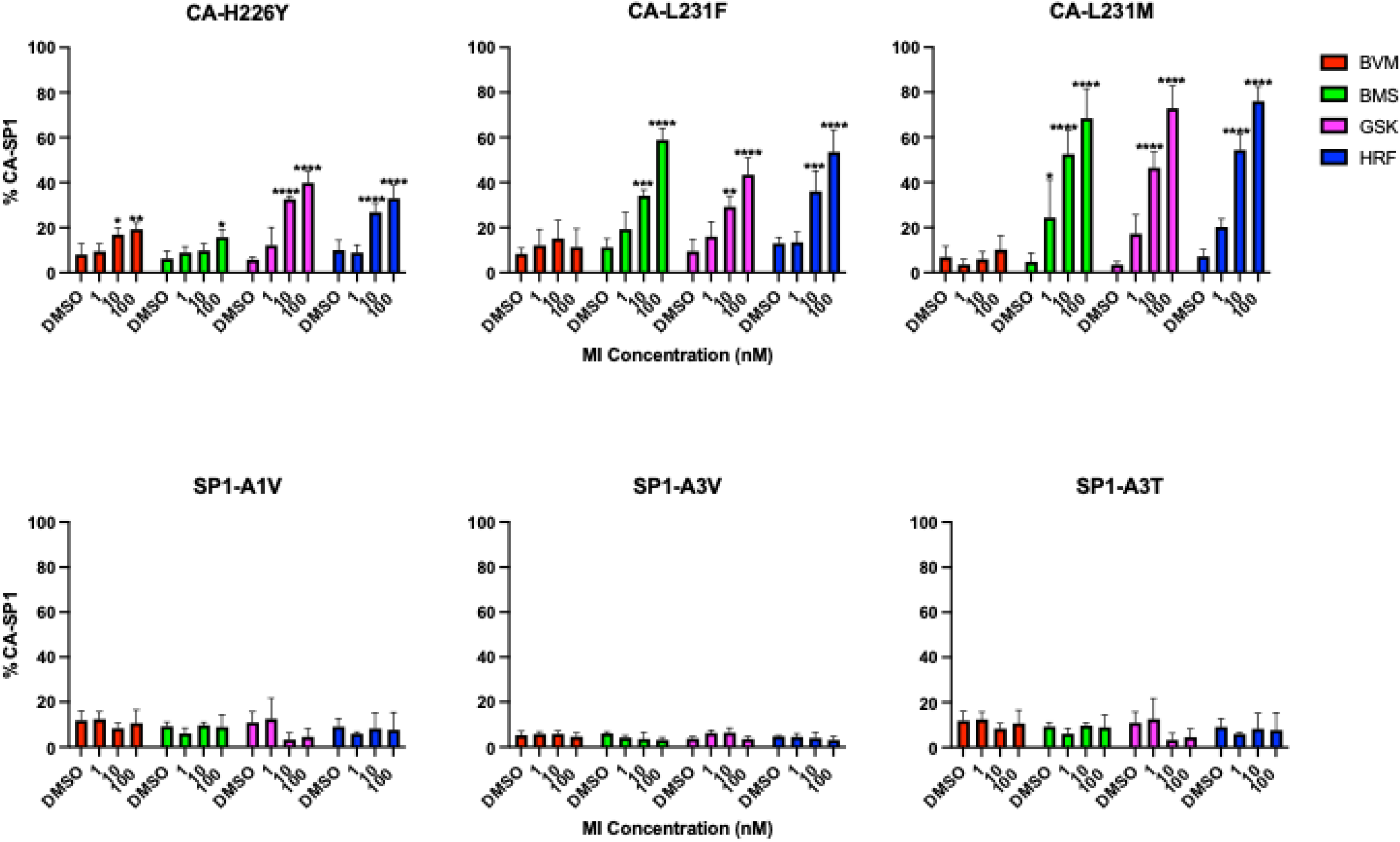
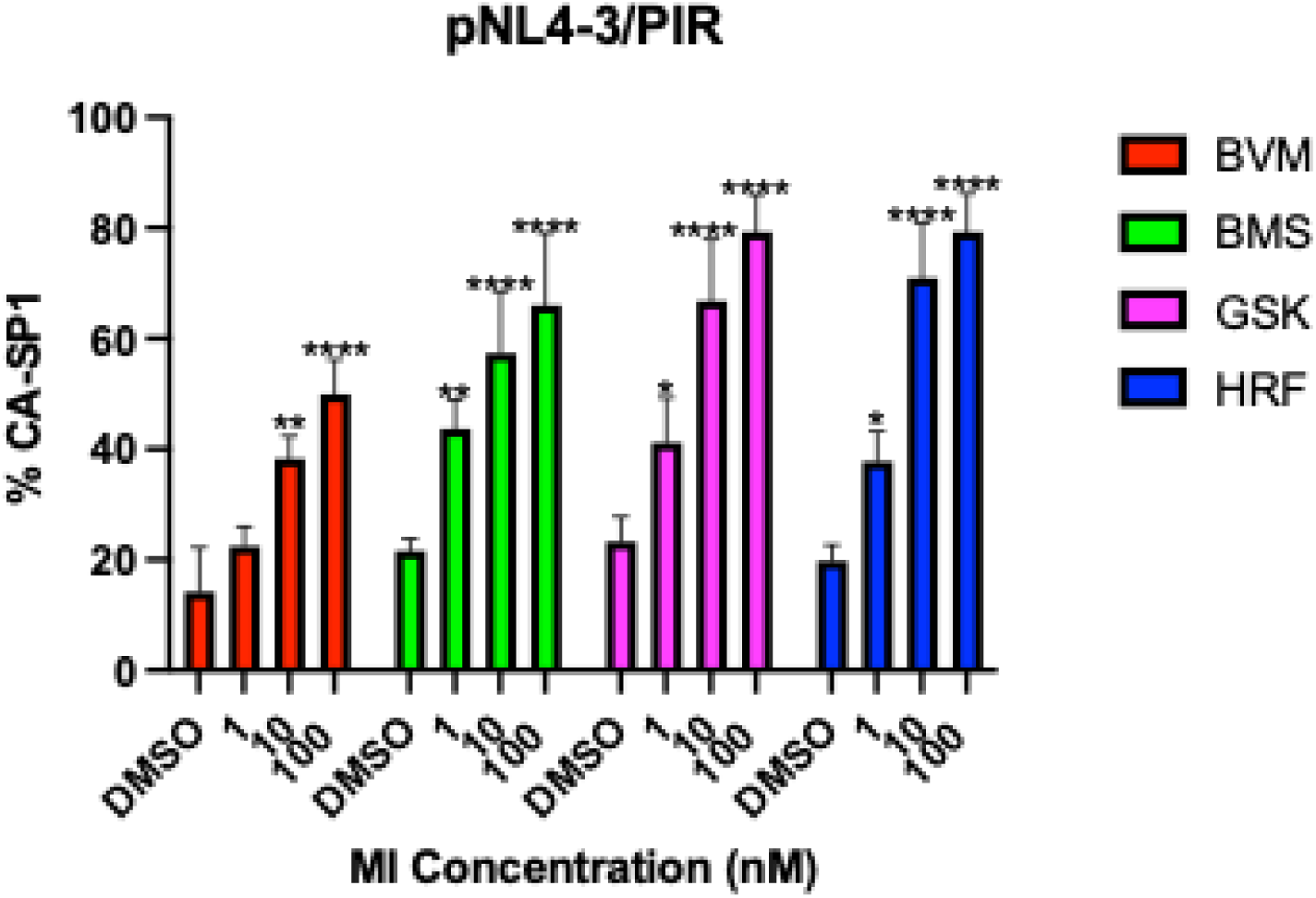
Inhibition of CA-SP1 processing by MIs across WT and mutant HIV-1 variants. Quantification of percent virion-associated CA-SP1 accumulation (% CA-SP1) in virus-producing cells treated with increasing concentrations (1, 10, and 100 nM) of BVM, BMS-955176 (BMS), GSK-2838232 (GSK), and HRF-4467 (HRF). Cells were metabolically labeled with [^35^S]Met/Cys for 2 h, and the radiolabeled virus-associated proteins were harvested by ultracentrifugation and analyzed directly by SDS-PAGE. Inhibition of CA-SP1 cleavage was quantified as the percentage of CA-SP1 relative to the total CA-SP1 plus CA. Panels show CA-SP1 levels for wild-type (pNL4-3 WT) and (A) CA-SP1 polymorphs (SP1-V7A, SP1-ΔV7, SP1-V7M, CA-V230I, and CA-V230I/SP1-V7A), (B). MI-resistant mutants (CA-H226Y, CA-L231F, CA-L231M, SP1-A1V, SP1-A3V, SP1-A3T), and (C) PR inhibitor-resistant (PIR) variant containing 5 mutations in PR (L10R/M46I/L63P/V82T/I84V). Data represent mean values +/-standard deviation (SD) from 3 independent experiments. Statistical significance relative to the respective DMSO control is indicated by asterisks (*P < 0.05, **P < 0.01, ***P < 0.001, ****P < 0.0001). Representative gels are shown in Fig. S1.

We next examined the ability of HRF-4467 to inhibit CA-SP1 processing in the context of CA and SP1 polymorphisms that compromise the activity of BVM (27, 28, 46, 47). This analysis was performed as described above with pNL4-3 derivatives containing the following amino acid substitutions: SP1-V7A, SP1-ΔV7, SP1-V7M, CA-V230I, and the double polymorphism CA-V230I/SP1-V7A. Consistent with previous reports, BVM showed minimal ability to inhibit CA-SP1 processing in the context of these polymorphisms (**Fig. 2A; Fig. S1A**). In contrast, HRF-4467 was able to potently inhibit CA-SP1 processing in the context of SP1-V7A and SP1-V7M, with CA-SP1 accumulation at ∼80%. HRF-4467 also inhibited SP1-ΔV7 and CA-V230I, but to somewhat lower levels (∼40-50% CA-SP1 accumulation). The double polymorph CA-V230I/SP1-V7A was not significantly inhibited by any of the MIs tested. In general, across this panel of CA-SP1 polymorphs, HRF-4467 displayed levels of inhibition that were higher than observed for BMS-955176 and comparable to those observed for GSK-2838232 (**Fig. 2A; Fig. S1A**).

In a previous study (6) we selected for mutants resistant to BVM. These included CA-H226Y, CA-L231F, CA-L231M, SP1-A1V, SP1-A3V and SP1-A3T. We next examined whether HRF-4467 was able to inhibit CA-SP1 processing in the context of these mutations. Consistent with our previous findings (6, 29), BVM showed little or no ability to inhibit CA-SP1 processing for these mutants. In contrast, HRF-4467 impaired CA-SP1 processing for CA-H226Y, CA-L231F and CA-L231M. GSK-2838232 and BMS-955176 also exhibited a statistically significant ability to inhibit CA-SP1 processing for these CA mutants. None of the MIs tested was able to inhibit CA-SP1 processing in the context of SP1-A1V, SP1-A3V or SP1-A3T (**Fig. 2B, Fig. S1B**).

We previously showed that BVM is able to inhibit CA-SP1 processing of a PI-resistant mutant containing five substitutions in PR (L10R/M46I/L63P/V82T/I84V) (48, 49). The ability of HRF-4467 and the other two second-generation MIs to inhibit this PI-resistant mutant was tested as described above. As expected, HRF-4467, BMS-955176, and GSK-2838232 were all able to inhibit CA-SP1 processing for this mutant to a degree higher than observed for BVM (**Fig. 2C; Fig. S1C**).

### HRF-4467 potently inhibits HIV-1 infectivity across a panel of CA-SP1 polymorphs and BVM-resistant mutants

Single-cycle infectivity assays were performed to compare the impact of BVM, HRF-4467, and the other second-generation MIs on virus infectivity. This analysis included WT NL4-3 and the CA and SP1 variants tested above in the CA-SP1 processing assay. Virus stocks were produced in 293T cells in the presence of increasing concentrations of MIs and used to infect the TZM-bl indicator cell line (50). 293T cells were treated with 24 concentrations of MIs ranging from 0.0125nM to 10 µM. The dose-response curves are presented in **Fig. 3**, and the IC_50_s calculated from these curves are presented in **Table 1**. We also calculated the maximum percent inhibition (MPI) from these data (**Table 2**) as described previously (29) (see Materials and Methods).

**Figure 3.**
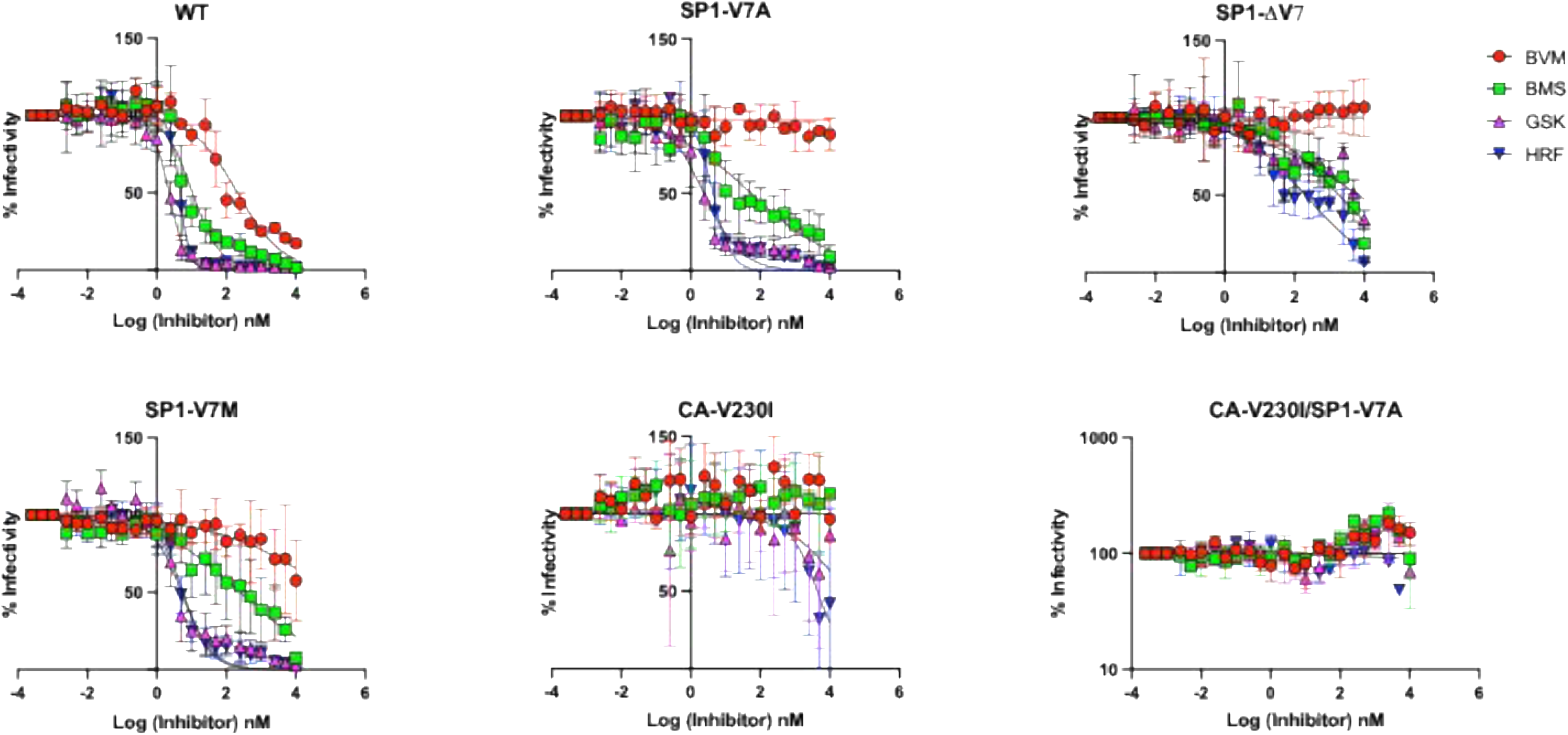
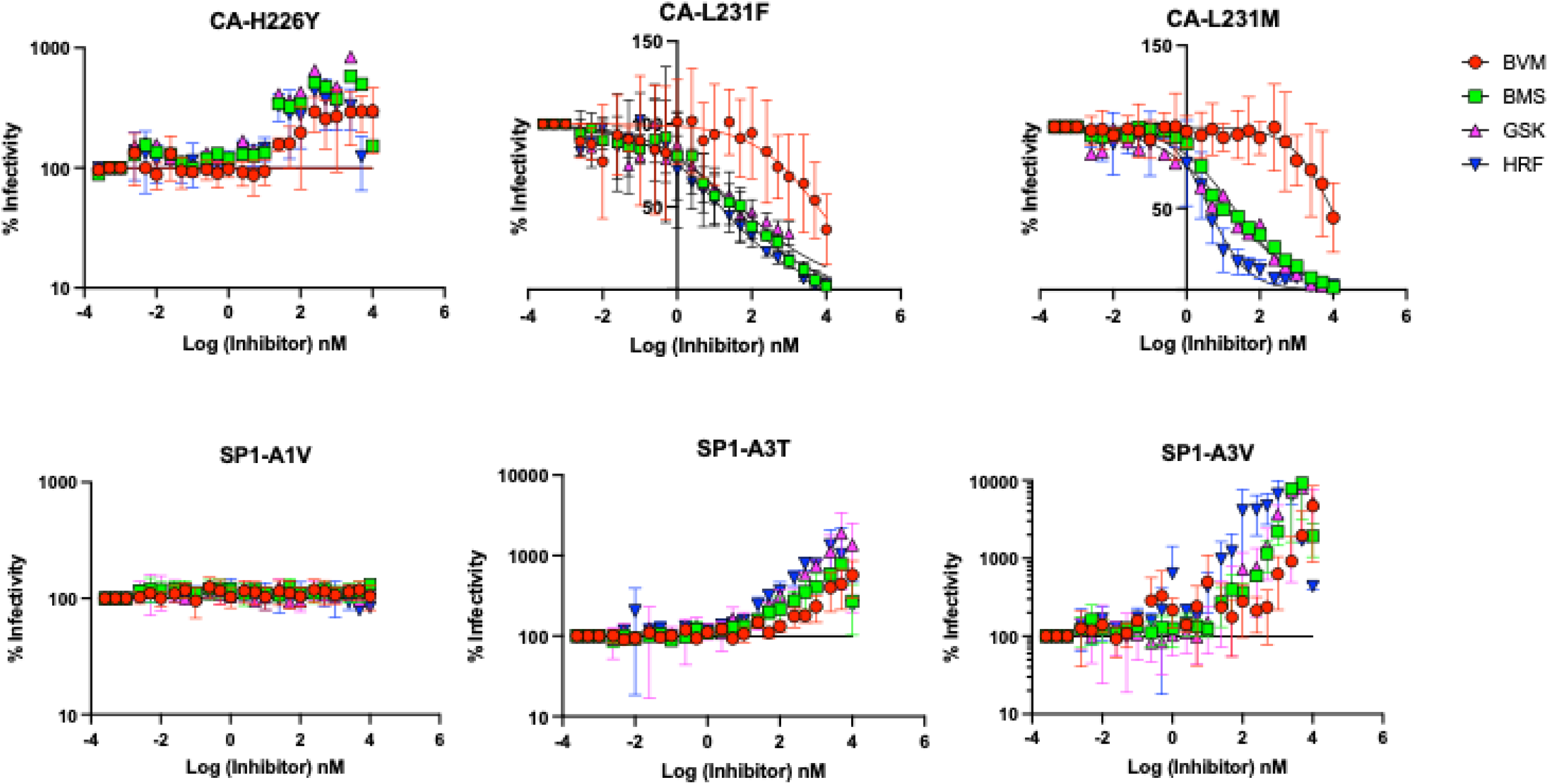
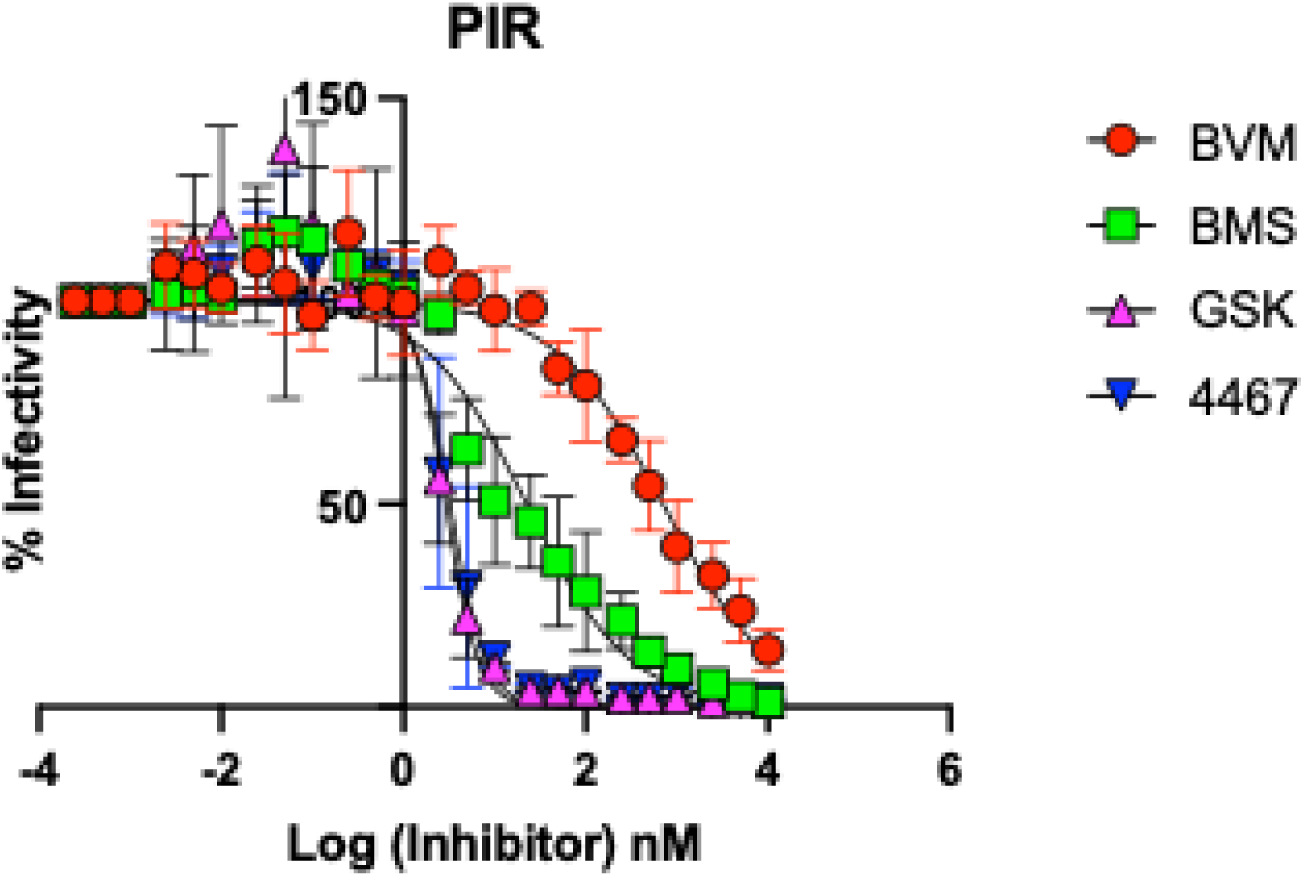
Inhibition of HIV-1 infectivity by MIs across WT and mutant HIV-1 variants. Dose-response curves monitoring viral infectivity (% infectivity) were measured in TZM-bl reporter cells across a range of 24 MI concentrations from 0.0125nM to 10μM for BVM (red circles), HRF-4467 (blue downward triangles), BMS-955176 (BMS) (green squares), GSK-2838232 (GSK) (purple triangles). Panels show responses for: (A) CA-SP1 polymorphs (SP1-V7A, SP1-ΔV7, SP1-V7M, CA-V230I, and CA-V230I/SP1-V7A), (B). MI-resistant mutants (CA-H226Y, CA-L231F, CA-L231M, SP1-A1V, SP1-A3V, SP1-A3T), and (C) PR inhibitor-resistant (PIR) variant containing 5 mutations in PR (L10R/M46I/L63P/V82T/I84V). Data represent mean values +/- standard deviation (SD) from 3 independent experiments, with curves fitted via non-linear regression.

**Table 1.** Inhibitory potency (IC_50_) of MIs against wild-type and mutant HIV-1 NL4-3 viruses. Values represent mean IC_50_ concentrations in nM, with standard deviations (SD) from at least three independent experiments shown in parentheses. Susceptibility is compared across compounds BVM, HRF-4467 (HRF), BMS-955176 (BMS), and GSK-2838232 (GSK), and against a panel of CA and SP1 mutants. Curves were fit using nonlinear regression as log(inhibitor) versus normalized response with a variable slope least-squares (ordinary) fit.

|  | **IC<sub>50</sub> (SD), nM** |  |  |  |
| **HIV-1 NL4-3** | BVM | BMS | GSK | HRF |
|---|---|---|---|---|
| **WT** | 208.5 (12.2) | 10.7 (8.1) | 2.2 (0.6) | 4.5 (1.1) |
| **SP1-V7A** | >10,000 | 55.0 (47.6) | 2.4 (1.2) | 2.2 (1.9) |
| **SP1-V7M** | >10,000 | 254.1 (18.2) | 5.0 (7.3) | 5.7 (2.9) |
| **SP1-ΔV7** | >10,000 | 3774 | >10,000 | 295.4 |
| **SP1-A1V** | >10,000 | >10,000 | >10,000 | >10,000 |
| **SP1-A3V** | >10,000 | >10,000 | >10,000 | >10,000 |
| **SP1-A3T** | >10,000 | >10,000 | >10,000 | >10,000 |
| **CA-H226Y** | >10,000 | >10,000 | >10,000 | >10,000 |
| **CA-V230I** | >10,000 | >10,000 | >10,000 | 4355 |
| **CA-L231F** | 5,849 | 32.1 (35.5) | 45.7 (46.7) | 14.5 (23.5) |
| **CA-L231M** | 8,882 | 19.8 (26.8) | 12.6 (12) | 4.1 (4.2) |
| **CA-230I/SP1-V7A** | >10,000 | >10,000 | >10,000 | >10,000 |
| **PIR** | 889.9 | 22.6 (24.7) | 2.9 (0.7) | 3.3 (1.8) |

**Table 2.** Maximum percent inhibition (MPI) of MIs against wild-type and mutant HIV-1 viruses. MPI for BVM, HRF-4467 (HRF), BMS-955176 (BMS), and GSK-2838232 (GSK) across various Gag polymorphs and BVM-resistant mutants. Standard deviations (SDs) were calculated from at least three independent experiments. MPI values were determined using the equation: MPI = 1 - (signal from the average at the two highest drug concentrations) / (signal from the no-drug control) × 100.

|  | **WT** | **SP1-V7A** | **SP1-V7M** | **SP1-Δ V7** | **SP1-A1V** | **SP1-A3V** | **SP1-A3T** | **CA-H226Y** | **CA-L231F** | **CA-L231M** | **CA-V230I** | **CA-V230I/SP1-V7A** | **PIR** |
|---|---|---|---|---|---|---|---|---|---|---|---|---|---|
| **BVM** | 83%<br>(0.8) | 11.9%<br>(3.1) | 19.2%<br>(16.4) | <1% | <1% | <1% | <1% | <1% | 45.5%<br>(29.3) | 39.6%<br>(36.7) | <1% | <1% | 80.6%<br>(6.6) |
| **BMS** | 98%<br>(0.5) | 83.8%<br>(10.3) | 83.2%<br>(4,1) | 64.8%<br>(14.2) | <1% | <1% | <1% | <1% | 96.1%<br>(1.7) | 96.9%<br>(0.52) | <1% | <1% | 98.1%<br>(0.3) |
| **GSK** | 99%<br>(0.7) | 97.3%<br>(0.7) | 96.4%<br>(1.4) | 41.3%<br>(10.5) | <1% | <1% | <1% | <1% | 94.0%<br>(0.9) | 98.0%<br>(0.2) | 43.6%<br>(6.2) | <1% | 98.5%<br>(0.03) |
| **HRF** | 98%<br>(0.2) | 97.1%<br>(0.7) | 96%<br>(3.0) | 90.2%<br>(3.6) | <1% | <1% | <1% | <1% | 96.9%<br>(1.4) | 97.3%<br>(0.01) | 62.9%<br>(2.4) | <1% | 98.3%<br>(0.4) |

In the single-cycle infectivity assays with WT NL4-3, BVM exhibited an IC₅₀ of ∼208 nM and an MPI of 83% (**Fig. 3A**, **Table 1**), consistent with our previous work (30). HRF-4467, GSK-2838232, and BMS-955176 displayed IC_50_s of ∼4.5, 2, and 11 nM, respectively, and MPIs of nearly 100% against WT NL4-3 (**Fig. 3A**, **Table 1 and 2**). In agreement with the CA-SP1 processing data, the SP1-V7A polymorph was largely insensitive to BVM (IC_50_ >10 μM; MPI ∼12%) but was inhibited by second-generation compounds, with an IC₅₀ of ∼ 54 nM and MPI of ∼84% for BMS-955176 and low single-digit nM IC_50_s and MPIs of 97% for GSK-2838232 and HRF-4467 (**Fig. 3A**, **Table 1 and 2**). SP1-V7M was not inhibited by BVM, whereas the second-generation MIs showed IC_50_s of 254 nM for BMS-955176 (MPI 83%) and low single-digit nM values for GSK-2838232 and HRF-4467 (MPIs 96%). SP1-ΔV7, CA-V230I, and the double polymorph CA-V230I/SP1-V7A were not inhibited by BVM. BMS-955176 exhibited an IC_50_ of 3774 nM against SP1-ΔV7 (MPI 65%). GSK-2838232 displayed an IC_50_ of >10 μm against SP1-ΔV7 (MPI 41%), and HRF-4467 an IC_50_ of 295 nM against this polymorph (MPI 90%). The CA-V230I single polymorph was weakly inhibited by GSK-2838232 (∼44% MPI) and HRF-4467 (∼63% MPI) (**Table 2**). The CA-V230I/SP1-V7A double polymorph was not appreciably inhibited by any of the MIs in the single-round infectivity assay, consistent with lack of statistically significant CA-SP1 accumulation (**Fig. 2A**).

All CA mutants selected for BVM resistance (6) were relatively insensitive to BVM, as expected. CA-H226Y was also resistant to the second-generation MIs in the single-round infectivity assay (**Fig. 3B**, **Table 1 and 2**), despite showing statistically significant CA-SP1 accumulation (**Fig. 2B**). Second-generation MIs showed IC_50_s between 4 and 45 nM for CA-L231F and CA-L231M, with MPIs between 95% and 98% for these two mutants (**Fig. 3B**, **Table 1 and 2**). The PI-resistant mutant was inhibited by BVM and the second-generation MIs, with HRF-4467 and GSK-2838232 displaying single-digit nanomolar IC₅₀s and MPI values of 98% (**Fig. 3C**, **Table 1 and 2**).

### HRF-4467 delays the replication of the V7A polymorph

Spreading replication assays were performed to assess the effects of BVM and the second-generation MIs on the replication kinetics of WT NL4-3 and the SP1-V7A variant (**Fig. 4**). The SupT1 T-cell line was transfected with WT or SP1-V7A molecular clones and cultured in the presence of 2 nM or 10 nM concentrations of each compound. Virus replication was monitored by RT activity. In untreated WT cultures, peak replication occurred on day 11 posttransfection. At the 2 nM MI concentration, peak replication was delayed to day 16 (BVM), day 18 (BMS-955176), day 21 (GSK-2838232), and day 18 (HRF-4467). At the 10 nM concentration, replication peaked at day 16 for BVM and day 18 for BMS-955176, whereas no detectable replication was observed in GSK-2838232- or HRF-4467-treated cultures. In the SP1-V7A background, replication in untreated cultures again peaked on day 11. At a 2 nM MI concentration, peak replication occurred on day 11 for BVM and BMS-955176, day 18 for GSK-2838232, and day 14 for HRF-4467. At a 10 nM concentration, replication peaked on day 9 for BVM and on day 18 for BMS-955176. No detectable V7A replication was observed in cultures treated with 10 nM HRF-4467 or GSK-2838232 during the 28-day time frame of the experiment (**Fig. 4**).

**Figure 4.**
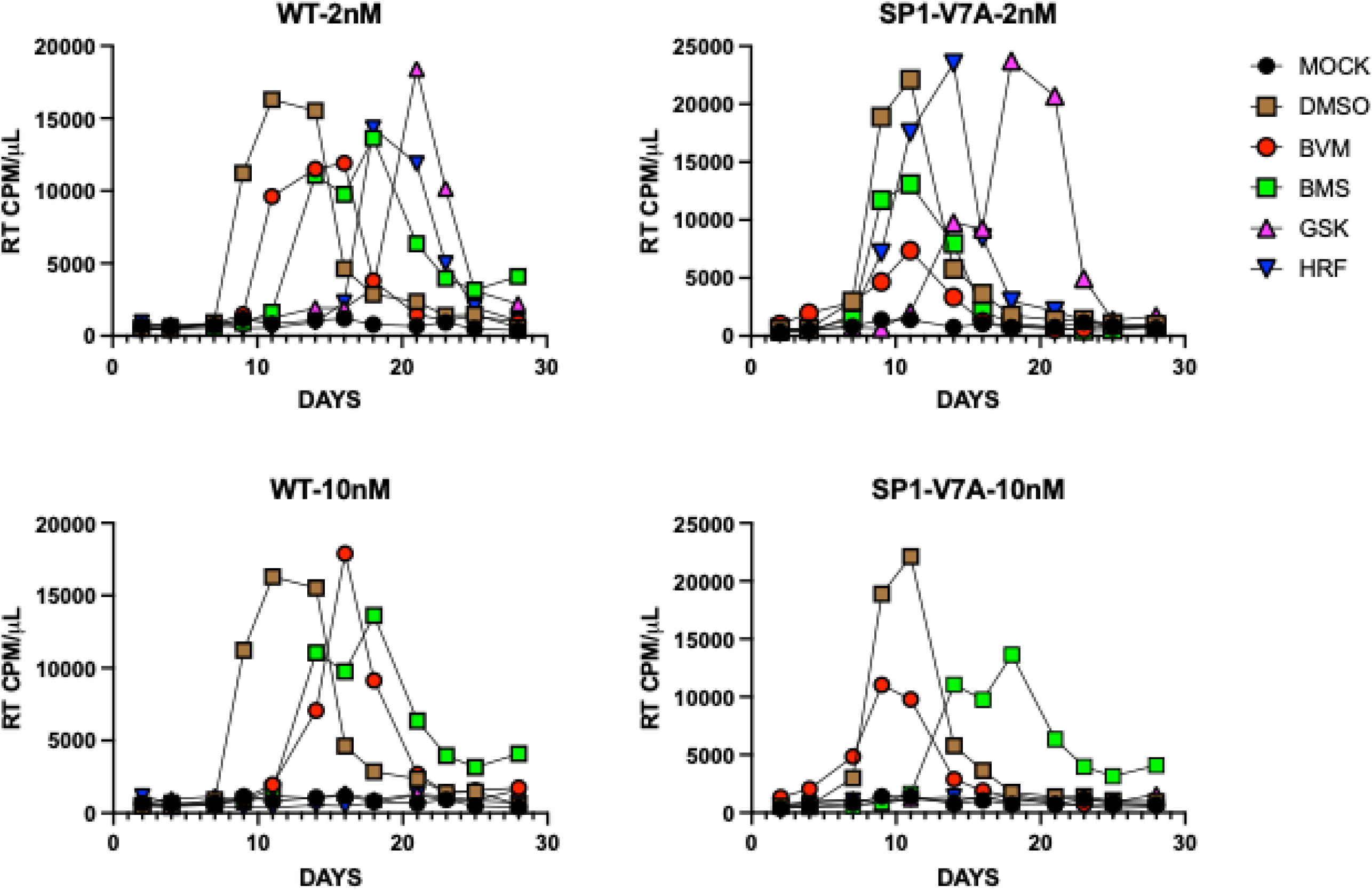
Inhibition of WT and SP1-V7A replication kinetics by MIs. The SupT1 T-cell line was transfected with WT or SP1-V7A molecular clones and cultured in the presence of 2 nM or 10 nM concentrations of each compound. Virus replication was monitored by RT activity.

### Rescue of the MI-dependent SP1-A3V mutant replication by second-generation MIs

We previously reported that replication of the assembly-defective SP1-A3V mutant is enhanced in the presence of BVM and the structurally distinct MI PF-96396 (6, 8). To determine whether second-generation MIs similarly rescue replication of SP1-A3V, and whether the degree of rescue correlates positively with the potency of the individual compounds, SupT1 cells were transfected with SP1-A3V and cultured in the presence of MIs at a concentration of 100 nM (**Fig. 5**). In DMSO control cultures, SP1-A3V replication peaked at 32 days posttransfection. BVM-treated cultures showed a small acceleration in replication kinetics relative to DMSO control, with a peak of RT activity on day 28. Replication in BMS-955176-, GSK-2838232-, and HRF-4467-treated cultures peaked earlier, on days 19, 12, and 10, respectively. These results demonstrate that the second-generation BVM analogs are able to rescue the replication of the replication-defective, MI-dependent mutant SP1-A3V and the ability of the MIs to rescue SP1-A3V replication is proportional to their antiviral potency.

**Figure 5.**
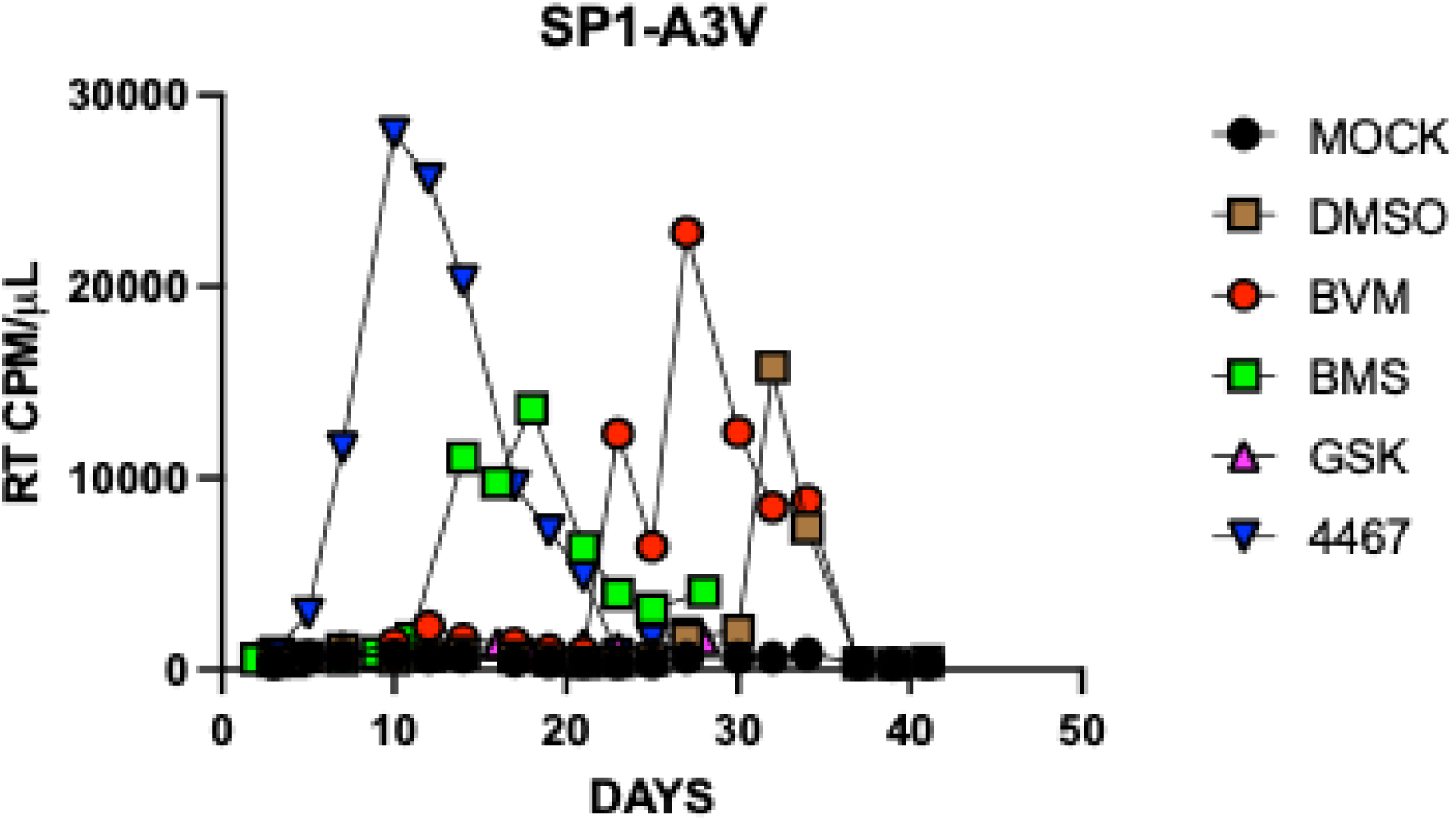
MIs rescue the replication of the MI-dependent mutant SP1-A3V. The SupT1 T-cell line was transfected with pNL4-3/SP1-A3V and cultured in the presence of MIs at a concentration of 100 nM. Virus replication was monitored by RT assay. MOCK and DMSO serve as negative and vehicle controls, respectively.

### Antiviral Activity of HRF-4467 in PBMCs

We next evaluated the ability of HRF-4467 to inhibit the replication of a multi-subtype panel of primary isolates in human PBMCs. For this analysis, we selected a representative viral isolate from subtype A, B, C, D, and G, and a subtype AE circulating recombinant form (CRF) (**Table 3**). These isolates contain a variety of polymorphisms in the “QVT” motif (SP1 residues 6-8) in addition to the SP1-V7A polymorph analyzed above (shown in bold font in **Table 3**).

**Table 3.** Antiviral activity of MIs against a multi-subtype panel of HIV-1 isolates in peripheral blood mononuclear cells (PBMCs). Amino acid sequences of the SP1 region for multi-clade panel of HIV-1 isolates are shown. The QVT motif spanning SP1 residues 6 to 8 is in bold. Data represent mean values ± standard deviation (SD) from two independent experiments. Values denoted with an asterisk(*) fell below the lowest tested concentration and represent GraphPad Prism best-fit values.

| **Isolate** | **Subtype** | **SP1** | **HRF-4467** | **BMS-955176** | **GSK-2838232** | **BVM** | **Azidothymidine (AZT)** |
|---|---|---|---|---|---|---|---|
| IC<sub>50</sub>(nM) |  |  |  |  |  |  |  |
| 92UG031 | A | AEAMS**QAQ**H | 2.89+/-1.00* | 2511+/-2039 | 1.49+/-2.10* | >10,000 | 2.67+/-1.31 |
| 92BR030 | B | AEAMS**QMT**N | 1.97+/-0.26* | 236+/-101 | <3.18 | 3905+/-4593 | 2.29+/-0.84 |
| 93IN101 | C | AEAMS**QAN**S | <3.18 | 5.81+/-4.65 | <3.18 | >10,000 | 1.64+/-0.07 |
| 99UGA07412MI | D | AEAMS**QVS**T | 2.19+/-0.79* | 8.57+/-5.12 | <3.18 | 67.2+/-38.4 | 5.24+/-1.31 |
| CMU02 | CRF01_AE | AEAMS**QAQ**H | <3.18 | 3.93+/-1.23 | <3.18 | >10,000 | 2.11+/-0.24 |
| JV1083 | G | AEAMS**QAS**G | <3.18 | 6.93+/-4.66 | <3.18 | >10,000 | 3.01+/-1.71 |

HRF-4467 demonstrated potent antiviral activity across the genetically diverse HIV-1 isolate panel, with IC_50_ values in the low-nanomolar range against all six isolates tested. The comparator GSK-2838232 showed similarly potent activity across the panel, whereas BMS-955176 exhibited greater variability in activity among isolates. BVM showed markedly reduced and variable activity, with IC_50_ values >10,000 nM against four of the six isolates tested. BVM exhibited measurable activity against 92BR030 (subtype B) and 99UG_A07412M1 (subtype D), with mean IC_50_ values of 3,905 and 67.2 nM, respectively. The control compound AZT demonstrated consistent antiviral activity across the panel, with mean IC_50_s ranging from 1.64 to 5.24 nM. No cytotoxicity was observed at the highest MI concentrations tested, with cytotoxic concentrations 50 (CC_50_) values of >10,000 nM. No cytotoxicity was observed for AZT (CC_50_ >1,000 nM).

### The MI-resistant mutant SP1-A1V remains sensitive to other classes of antiretrovirals

In early studies, we selected for the BVM-resistant mutant SP1-A1V (4, 6), and this mutant has been shown in subsequent studies by us and others to be broadly resistant to MIs both in cell culture and in clinical trial participants (8, 29, 38, 51–54). Our expectation was that SP1-A1V would remain sensitive to other classes of antiretrovirals with molecular targets and mechanisms of action distinct from those of MIs. Indeed, IC_50_ calculations similar to those described above showed that SP1-A1V exhibits sensitivity to RT and IN inhibitors similar to that of WT NL4-3 (Fig. S3).

### HRF-4467 binding stabilizes SP1 and NC in a helical conformation

We previously reported MAS NMR structures of the HIV-1 CA_CTD_-SP1 complex with IP6 alone and with IP6 + BVM (14). As indicated in Fig. 1, the second-generation MI HRF-4467 has additional functional groups at both termini relative to the parent molecule. We therefore hypothesized that HRF-4467 would further stabilize the CA-SP1 six-helix bundle by establishing additional contacts with residues in the downstream NC domain beyond SP1. To test this hypothesis, we assembled a CA_CTD_-SP1-NC_11_ protein, containing CA, SP1, and the first eleven residues of NC, and tested it with IP6 alone, BVM and IP6, and HRF-4467 and IP6.

MAS NMR spectra indicate that, in the absence of MI and in the presence of BVM, residues spanning CA-H226 through SP1-T10 adopt a helical conformation forming a junction helix, whereas the SP1 residues A11–M14, together with the NC11 residues, remain dynamically disordered (**Fig. 6 and Fig. S3**). Interestingly, the CORD spectra of BVM-bound CA_CTD_-SP1 and CA_CTD_-SP1-NC_11_ assemblies are indistinguishable (**Fig. S3**) with no peaks arising from the NC_11_ residues. These observations indicate that BVM has no significant effect on NC_11_ residues. In contrast, upon the addition of HRF-4467 to the CA_CTD_-SP1-NC_11_/IP6 complex, the junction helix extends to SP1-I13, and the first six residues of the NC domain (the NC_11_ I1–F6) adopt a well-defined helical conformation (**Fig. 6** and submitted). Signals corresponding to SP1-M14 and the NC_11_ tail (NC_11_ residues R7–K11) are absent from the dipolar-based experiments, indicating that these residues remain dynamic in the presence of HRF-4467 (**Fig. 6b**).

**Figure 6.**
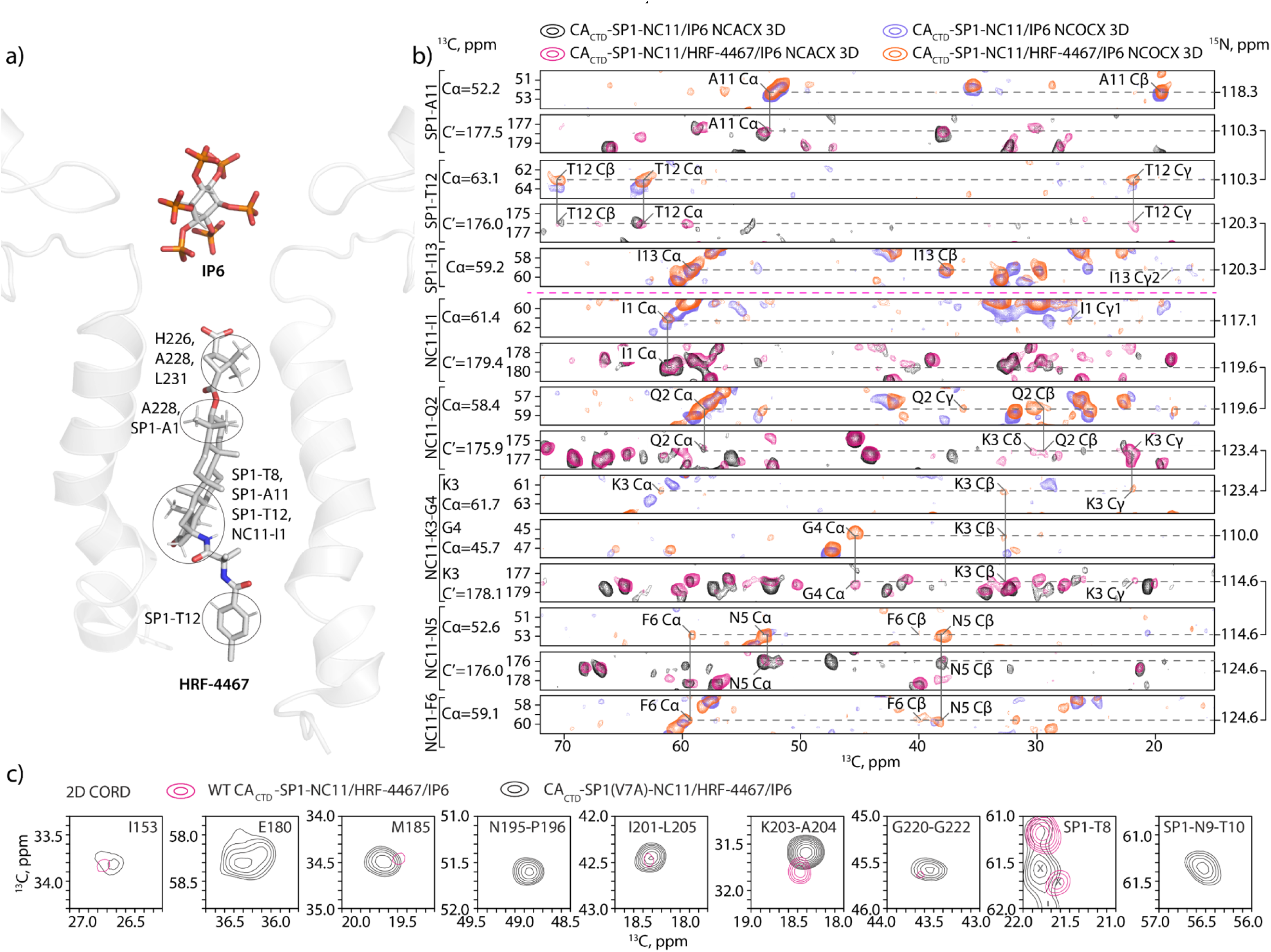
Binding and orientation of HRF-4467 to CA_CTD_-SP1-NC11 assemblies. a) Cartoon representation of the MAS NMR structural model of a single CA_CTD_-SP1-NC11 in the presence of HRF-4467 and IP6, both shown in stick representation. Only two protein chains are shown for clarity. Circles mark the positions of the inhibitor protons that exhibit correlations with the protein residues indicated. b) Representative strips of 3D MAS NMR spectra illustrating sequential assignments for residues SP1 A11–I13 and NC I1–F6. The NCACX 3D strips for CA_CTD_-SP1-NC11/IP6 and CA_CTD_-SP1-NC11/HRF-4467/IP6 are shown in gray and magenta, and the NCOCX 3D strips in purple and orange, respectively. c) Overlay of selected regions of 2D CORD spectra of WT CA_CTD_-SP1-NC11/HRF-4467/IP6 (magenta) and CA_CTD_-SP1(V7A)-NC11/HRF-4467/IP6 (black) assemblies.

The MI’s binding position and orientation are well defined by multiple protein–inhibitor and IP6–inhibitor correlations (**Fig. 6a**). HRF-4467 is positioned slightly lower in the binding pocket compared to BVM, consistent with its bulkier 3’ substituent. Its orientation within the six-helix bundle pore resembles that of BVM, with the cyclobutyl ring oriented toward IP6 and the phenyl ring toward NC residues. Notably, in our model, HRF-4467 extends to the NC_11_ I1 residue while exerting a pronounced effect by stabilizing the downstream residues in a helical conformation.

As shown above, virological assays indicate that HRF-4467 shows similar inhibitory activity against both WT and the BVM-resistant SP1-V7A variant. Comparison of the MAS NMR data obtained for the two corresponding CA_CTD_-SP1 complexes reveals that CA_CTD_-SP1(V7A)-NC_11_ variant is globally more rigid in the presence of HRF-4467 and IP6 than the WT protein. Specifically, microsecond-to-millisecond dynamics of CA_CTD_ residues in CA helices 9 (CA-E180 and M185) and 10 (CA-N195, P196, I201, K203, A204, and L205) are quenched, as evidenced by stronger cross-peaks present in the CP-based spectra (**Fig. 6c**). This effect may arise from the differences in IP6 orientation within the CA_CTD_-SP1-NC_11_ and CA_CTD_-SP1(V7A)-NC_11_ complexes, consistent with our previous report (13), where CA_CTD_ residues in helix 10 (CA-P196 and C198) are also rigidified in CA_CTD_-SP1/PF-46396/IP6 complexes, and additional cross-peaks are observed between CA_CTD_-C198 and CA_CTD_ residues 157 and 160, which form a part of the IP6-binding region. Residues in the CA_CTD_ loops (CA-I153, G220, and G222) also show reduced dynamics. Notably, the dynamics of residues downstream of SP1-V7A in the junction helix (SP1-T8, N9, and T10) are likewise quenched, indicative of a more stable junction helix.

## DISCUSSION

In this study, we analyzed the antiviral activity of the novel second-generation MI HRF-4467, a compound that was the culmination of a medicinal chemistry campaign that tested hundreds of BVM analogs. The results show that HRF-4467 effectively blocks CA-SP1 processing, delays viral replication, and reduces virus infectivity across a broad range of HIV-1 variants that are resistant to the first-generation MI BVM. The antiviral potency of HRF-4467 was similar to, or exceeded, that of the two comparators GSK-2838232 and BMS-955176. We also report on the structural consequences of HRF-4467 binding to the CA-SP1 six-helix bundle by MAS NMR in the context of a CA_CTD_-SP1-NC11 construct. We found that HRF-4467 affects IP6 and the junction helix similarly to BVM: cofactor dynamics are arrested upon MI binding, and the junction helix formed in the presence of HRF-4467 is longer and more rigid. The increased potency of HRF-4467 against the BVM-resistant SP1(V7A) variant may reflect the enhanced stability of the junction helix relative to the WT CA_CTD_-SP1-NC11/HRF-4467/IP6 complex. These observations may explain HRF-4467’s enhanced potency relative to BVM, while the unique stabilization of the NC residues inferred from its binding mode suggests a novel strategy for maturation inhibition.

Over the past decade, several MIs have been tested in clinical trials: GSK-3532795/BMS-955176 showed a >1 log_10_ decline in viral loads in 11 days in a phase IIa clinical trial (55), but a longer-term phase IIb trial showed that treatment with this compound led to resistance and gastrointestinal intolerability (54). Since the work reported here was initiated, the BMS-955176 analog GSK-3640254 was identified (56). This compound exhibits a more favorable resistance profile than BMS-955176, and no tolerability issues were observed in a phase IIa trial (57). In a phase IIb trial, a 2-drug regimen that combined GSK-3640254 with the integrase strand transfer inhibitor dolutegravir (DTG) exhibited similar efficacy to DTG plus lamivudine (3TC) (58, 59). A derivative of GSK-3640254, VH3739937 (or GSK-3739937) (41, 60) was identified that showed some efficacy against the SP1-A1V MI-resistant mutant (41) and exhibited no safety concerns and a longer oral half-life than GSK-3640254 (40).

We show here that HRF-4467 exhibits potent antiviral activity against a broad, multi-subtype panel of primary HIV-1 isolates. However, some of the mutations around the CA-SP1 junction that we originally obtained in selections for BVM resistance (4, 6) are also insensitive to the second-generation MIs tested, including HRF-4467. The SP1-A1V mutation in particular has been identified in a number of studies as conferring resistance to BVM, PF-46396, and second-generation MIs and has emerged in cell culture selection experiments and in MI-treated individuals (4, 6, 8, 29, 41, 51). It is important to note, however, that unlike many of the naturally occurring polymorphisms in SP1, the SP1-A1V mutation is very rare in naturally circulating strains of HIV-1, with a prevalence of approximately 0.01% among more than 30,000 HIV-1 sequences in the Los Alamos HIV Sequence Database (https://www.hiv.lanl.gov/content/sequence/HIV/mainpage.html; (29). The SP1-A1V mutant also remains susceptible to other classes of antiretrovirals, as shown here and as predicted because the target of MIs is distinct from that of other antiretrovirals. Thus, in combination antiretroviral therapy, SP1-A1V replication would be blocked by other inhibitor(s) in a multi-drug regimen. The SP1-A1V mutation increases CA-SP1 processing kinetics, indicating a more dynamic SP1 region, a prediction borne out by structural studies (14) and molecular dynamics simulations (16).

We previously reported that several mutants obtained in selections with BVM (6) or PF-46396 (8) were not only MI resistant but also were dependent on the inhibitor for their replication. The mutations that confer MI dependence fall within the CA major homology region (MHR) (e.g., CA-G156E, CA-P157S, CA-P160L), in CA near the CA-SP1 cleavage site (CA-G225D), and in SP1 residue 3 (SP1-A3V and A3T). We also subsequently found that the assembly defect imposed by mutating the IP6-binding residue CA-K158 could be rescued by the MI PF-46396 (61). The general mechanism behind MI dependence is that HIV-1 escapes the six-helix bundle-stabilizing effect of MI, and consequent inhibition of CA-SP1 processing, by acquiring mutations that destabilize the six-helix bundle. Because the six-helix bundle plays an important role in assembly of the immature Gag lattice, these six-helix bundle-destabilized mutants are thus assembly defective. We proposed that binding of MI to the six-helix bundle offsets this destabilization, rendering these mutants MI dependent (3, 61). The results presented here support this model, and demonstrate that the capacity to rescue the replication of the MI-dependent mutant SP1-A3V correlates directly with its antiviral activity, presumably because the more potent MIs induce greater six-helix bundle stabilization than less potent MIs like BVM.

In summary, this study establishes HRF-4467 as a potent second-generation MI that effectively blocks CA-SP1 processing, delays viral replication, and reduces infectivity across a broad spectrum of HIV-1 variants, including many of those resistant to BVM. Collectively, these findings, along with work from other groups, further validate the CA-SP1 interface as a structurally vulnerable and biologically informative target and provide a framework for the rational design of additional MIs. The development of such inhibitors will be essential to address the ongoing emergence of drug-resistant HIV-1 strains and to relieve challenges associated with long-term tolerability of existing antiretroviral regimens.

## MATERIALS AND METHODS

### Cell culture and transfection

293T and TZM-bl cells (NIH AIDS Reagent Program, NIH ARP) were maintained in Dulbecco’s modified Eagle medium (DMEM) supplemented with 10% (vol/vol) fetal bovine serum (FBS). The SupT1 T-cell line (NIH ARP) was maintained in RPMI-1640 supplemented with 10% (vol/vol) FBS. All culture media were supplemented with 2 mM L-glutamine, penicillin (100 U/mL), and streptomycin (100 µg/mL). 293T cells were transfected using Lipofectamine 2000 (Invitrogen) according to the manufacturer’s instructions. SupT1 cells were transfected using DEAE-dextran and cultured in the presence or absence of MIs as indicated. Virus-containing supernatants were collected every 2–3 days, and viral replication was monitored by RT activity.

### Plasmids

The full-length HIV-1 subtype B molecular clone pNL4-3 (62) was used in this study. pNL4-3 derivatives containing mutations spanning the CA-SP1 junction have been described previously (6, 27). These include SP1-A1V, SP1-A3V, SP1-A3T; SP1-V7A, SP1-V7M, SP1-ΔV7, CA-H226Y, CA-V230I, CA-L231F, and CA-L231M. The double mutant pNL4-3 CA-V230I/SP1-V7A, selected as a BVM-resistant polymorph from mixed recombinant patient-derived HIV-1 isolates (63) was also used. The pNL4-3/PIR clone, containing PR inhibitor resistance mutations (L10R, M46I, L63P, V82T, and I84V) that confer resistance to multiple structurally diverse PR inhibitors (49) was obtained from the NIH ARP.

### CA-SP1 accumulation assay

CA-SP1 accumulation assays were performed as previously described (6) with some modifications. Briefly, 293T cells were transfected with WT or mutant pNL4-3 molecular clones. BVM or second-generation MIs were added at the time of transfection and maintained throughout the radiolabeling. Transfected cells were starved for 30 min in Cys/Met-free medium and then metabolically labeled for 2 h with [^35^S]Cys/Met Pro-Mix (Revvity). Virions were harvested from culture supernatants by ultracentrifugation at 100,000 × g for 25 min. Virus pellets were resuspended in 1× Triton buffer and 6× SDS sample buffer, and viral proteins were resolved by SDS–PAGE on 15% polyacrylamide gels. Gels were exposed to phosphorimager screens (Fuji), scanned using an Azure Sapphire Biomolecular Imager (Azure Biosystems), and band intensities were quantified using Quantity One software (Bio-Rad). CA-SP1 accumulation was quantified as the percentage of CA-SP1 relative to the total CA-SP1 plus CA.

### Measurement of antiviral IC₅₀s

To quantify the ability of the MIs to inhibit the infectivity of WT and mutant NL4-3-derived viruses, IC₅₀ values were determined using single-cycle infectivity assays. 293T cells were transfected with WT or mutant molecular clones and treated with 24 concentrations of BVM or second-generation MIs ranging from 0.0125nM to 10 µM. Virus-containing supernatants were harvested, normalized for RT activity, and used to infect TZM-bl cells. Luciferase activity was measured 48 h post-infection. Infectivity data were analyzed using GraphPad Prism 7 for macOS. Dose-response curves were generated by nonlinear regression using a variable-slope model (log[inhibitor] versus normalized response). Maximum percent inhibition (MPI) was calculated using the equation: MPI = 1 − [(signal at highest drug concentration)/(signal from no-MI control)] × 100.

### Antiviral activity of HRF-4467 against a panel of primary HIV-1 isolates

MIs were evaluated for antiviral activity using a conventional in vitro PBMC-based HIV-1 replication assay. In brief, PBMCs were isolated by ficoll density-gradient centrifugation from fresh, HIV-1- and HBV-seronegative leukapheresis products obtained from the New York Blood Center. PBMCs from three independent donors were counted separately by trypan blue exclusion and activated for 72 h in RPMI-1640 supplemented with 10% FBS, penicillin/streptomycin, 0.5 µg/mL phytohemagglutinin (PHA), and 20 IU/mL recombinant human interleukin-2 (rhIL-2) at 37°C in a humidified atmosphere containing 5% CO₂. Following the 72-h activation period, cell viability was confirmed to be >90% and PBMCs from the three donors were pooled in equal cell-number proportions and resuspended in RPMI-1640 supplemented with 10% FBS, 2 mM L-glutamine, 1× nonessential amino acids, penicillin/streptomycin, and 20 U/mL rhIL-2 for immediate use in antiviral and cytotoxicity assays. To quantify the anti-HIV-1 activity of test compounds, pooled PBMCs were adjusted to 1 × 10⁶ cells/mL and seeded at 5 × 10⁴ cells/well in 96-well round-bottom plates. Test compounds were then added to each test well (eight-point half-log dilutions) and incubated with cells for 1 hour prior to adding virus. MIs were evaluated from 3.16 nM to 10 µM, whereas AZT was evaluated from 0.316 to 1,000 nM. To evaluate breadth of activity, test compounds were assessed against HIV-1 isolates representing multiple genetic subtypes: 92UG031 (subtype A), 92BR030 (subtype B), 93IN101 (subtype C), 99UG_A07412M1 (subtype D), CMU02 (CRF01_AE), and JV1083 (subtype G). Pre-titered HIV-1 isolates (MOI ∼ 0.01) were added to respective test and appropriate control wells. Cultures were incubated in parallel at 37°C in a humidified atmosphere containing 5% CO₂ for 7 days prior to quantifying HIV replication. HIV-1 replication was quantified by measuring p24 antigen levels in culture supernatants using the AlphaLISA p24 assay. Antiviral activity was determined as the IC_50_ calculated from p24 concentration-response curves using GraphPad Prism. Antiviral activity data represent two independent experiments (N=2), with quantifiable IC_50_ values reported as mean ± SD and values outside the tested concentration range reported as < or > the corresponding assay limit. Where the calculated IC_50_ fell below the lowest concentration tested but could be estimated from the concentration-response curve, the GraphPad Prism best-fit value was reported as an estimate. Half maximal compound cytotoxicity (CC_50_) was evaluated in parallel using the CytoTox-ONE Homogeneous Membrane Integrity Assay (Promega) using uninfected PBMC cultures prepared and treated under conditions corresponding to those used in the antiviral assay.

### MAS NMR spectroscopy and data processing

3D MAS NMR experiments on U-^13^C,^15^N-CA_CTD_-SP1-NC11/IP6, U-^13^C,^15^N-CA_CTD_-SP1-NC11/BVM/IP6, and U-^13^C,^15^N-CA_CTD_-SP1-NC11/HRF-4467/IP6 microcrystalline samples were performed at 14.1 T on a Magnex/Bruker AVIII HD spectrometer outfitted with a 3.2 mm HCN E-Free probe. The Larmor frequencies were 599.8 MHz (^1^H), 150.8 MHz (^13^C), and 60.8 MHz (^15^N). The MAS frequency was 14 kHz, controlled to within ±10 Hz by a Bruker MAS controller. The sample temperature was maintained at 4±1 °C using the Bruker temperature controller. The typical 90° pulse lengths were 2.5 μs (^1^H), 3.0 μs (^13^C), and 4.7 μs (^15^N). The ^1^H-^15^N cross-polarization (CP) contact time was 1.4 ms. The typical radio frequency (rf) fields during ^1^H-^15^N CP were 65 kHz (^1^H) and 50 kHz (^15^N) with a linear 20% amplitude ramp applied on ^1^H. The contact time for the band-selective ^15^N-^13^C magnetization transfer was 6.5 ms. The rf fields were 35/34 kHz (^13^C) and 21/49 kHz (^15^N) for NCA and NCO transfers, respectively. The CORD (64) mixing time was 50 ms; the ^1^H field strength during CORD was 14 kHz. SPINAL-64 (65) decoupling (80 kHz) was used during the evolution and acquisition periods.

2D MAS NMR experiments on the microcrystalline U-^13^C,^15^N-CA_CTD_-SP1-NC11/BVM/IP6 and U-^13^C,^15^N-CA_CTD_-SP1-NC11/HRF-4467/IP6 and the corresponding samples of the SP1(V7A) variant were performed on a 20.0 T Bruker AVIII spectrometer outfitted with a 3.2 mm HCN E-Free probe. The Larmor frequencies were 850.4 MHz (^1^H), 213.9 MHz (^13^C), and 86.2 MHz (^15^N). The MAS frequency was 14 kHz, and the sample temperature was maintained at 4±1 °C. The typical 90° pulse lengths were 2.6 μs (^1^H), 3.6 μs (^13^C), and 4.6 μs (^15^N). The ^1^H-^13^C CP contact time was 1.2 ms with a typical rf field of 49 kHz (^13^C) and 66 kHz (^1^H) applied using a linear 20% amplitude ramp on ^1^H. The CORD mixing time was 50 ms; the ^1^H field strength during CORD was 14 kHz. SPINAL-64 decoupling (80 kHz) was used. All MAS NMR spectra were processed using NMRPipe. The ^15^N and ^13^C signals were referenced to the external standards ammonium chloride and adamantane, respectively.

---

**Fig. S1.**
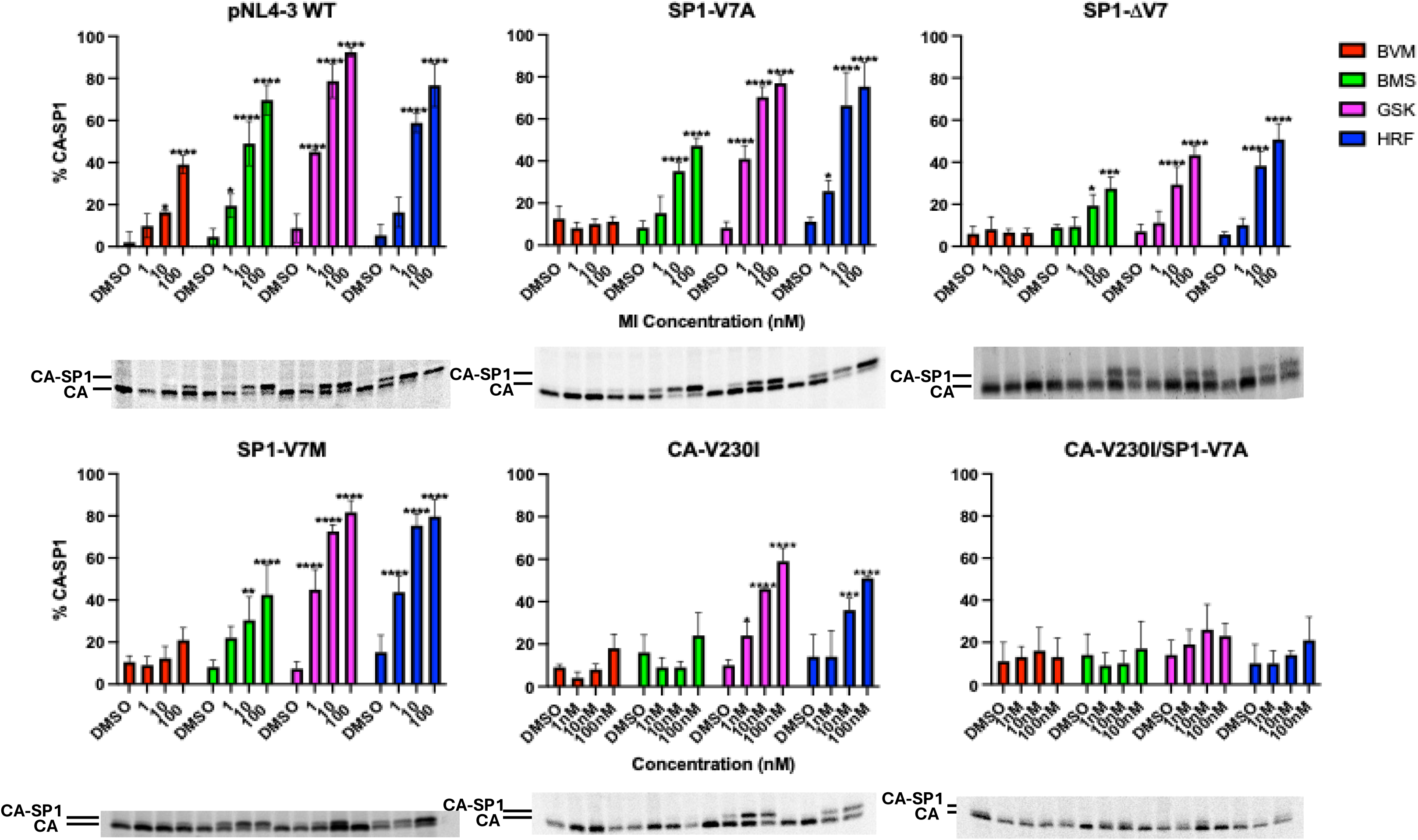
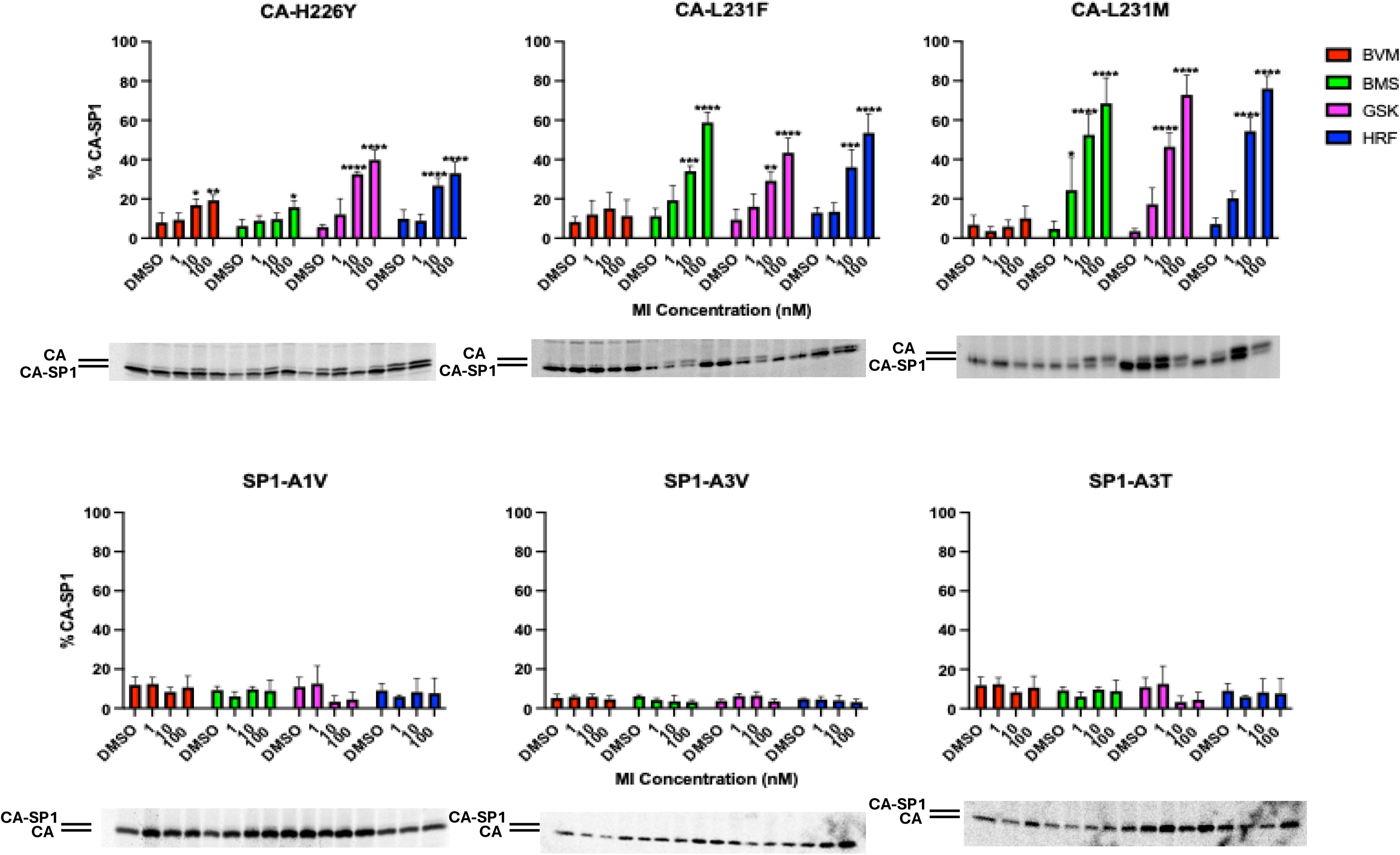
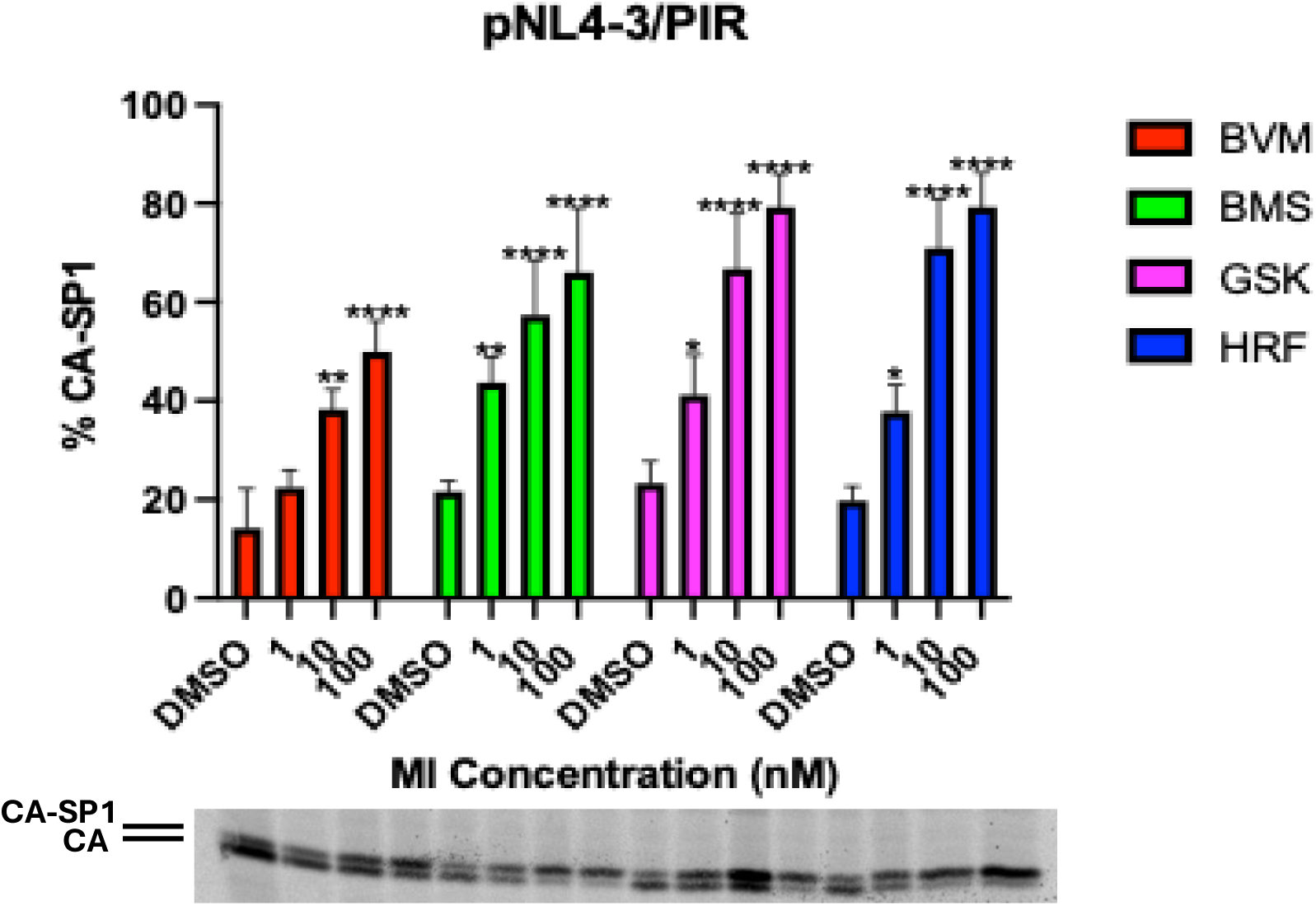
Representative gels accompanying Fig. 2. See Fig. 2 legend for details. The data in Fig. 2 (quantification of CA-SP1 cleavage efficiency) are repeated for clarity. The positions of CA-SP1 and CA bands on the gels are indicated.

**Fig. S2.**
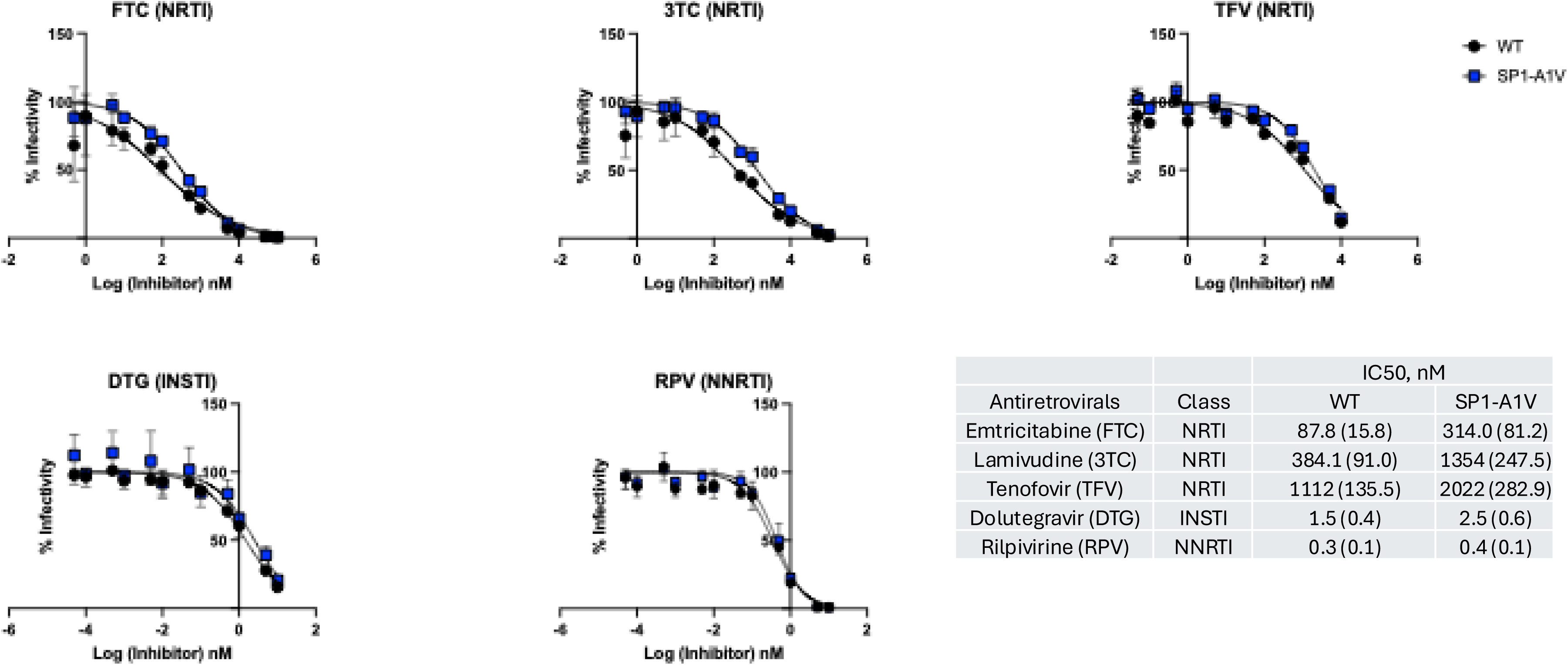
The MI-resistant mutant SP1-A1V remains sensitive to other classes of antiretroviral inhibitors. Single-round infectivity assays and IC_50_ calculations were performed as described in the Fig. 3 legend. The analysis used the nucleoside RT inhibitors (NRTIs) emtricitabine (FTC), lamivudine (3TC), and tenofovir (TFV); the non-nucleoside RT inhibitor (NNRTI) rilpivirine (RPV); and the integrase strand transfer inhibitor (INSTI) dolutegravir (DTG). Virus-containing supernatant were treated with 12 concentrations ranging from 0.5nM to 10μM for FTC and 3TC, 0.05nM to 10μM for TFV, and 5pM to 10nM for RPV and DTG. Data are from three independent experiments, with standard deviations in parentheses.

**Fig. S3.**
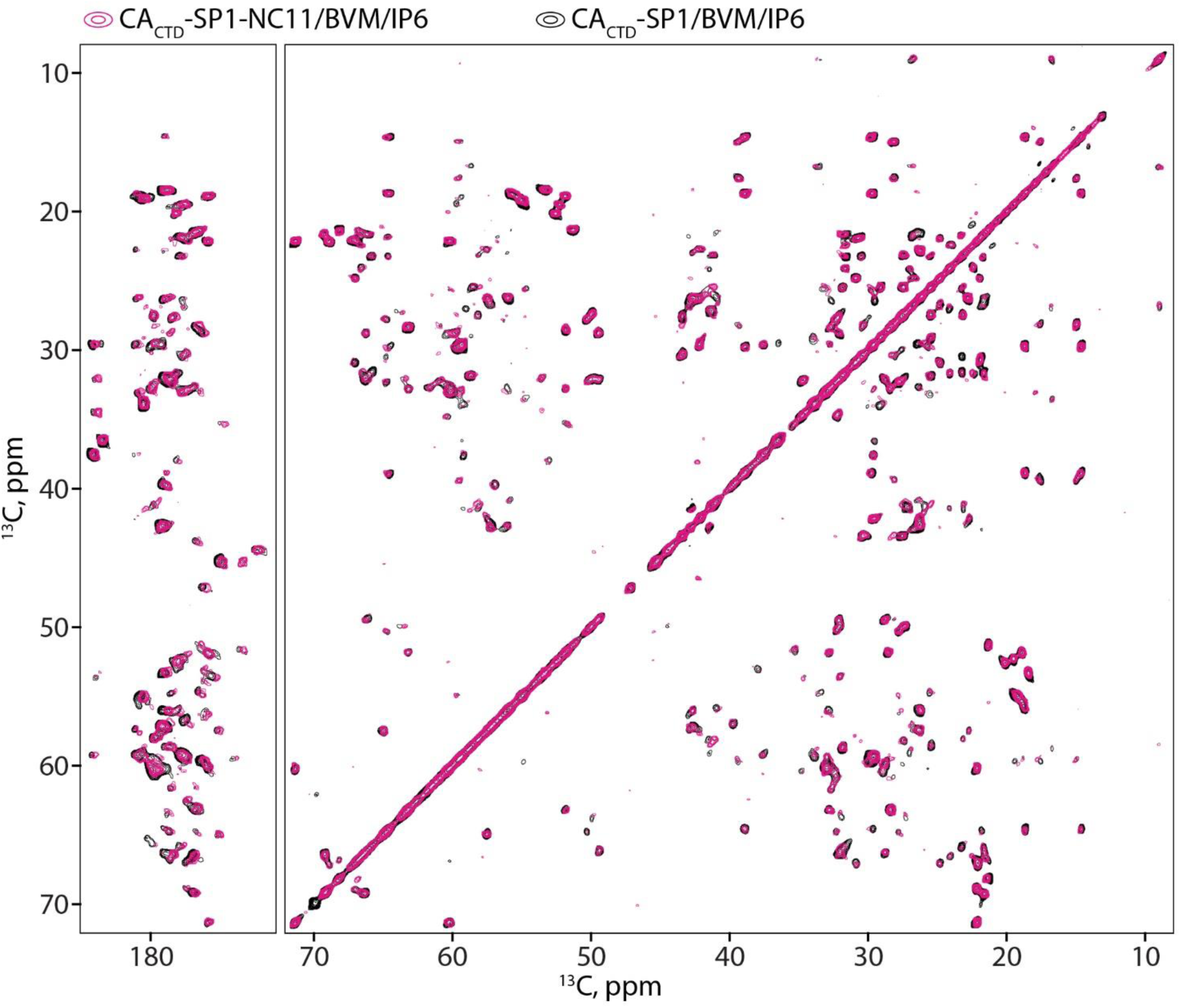
Superposition of 2D CORD spectra of U-^13^C,^15^N-CA_CTD_-SP1/BVM/IP6 (black) and CA_CTD_-SP1-NC11/BVM/IP6 (magenta). The spectra were recorded at 14.1 T, with MAS frequency of 14 kHz. The CORD mixing time was 50 ms.

## Supplemental Materials and Methods

Second-generation MIs BMS-955176 (BMS) and GSK-2838232 (GSK) were purchased from AdooQ Biosciences.

### Synthesis of HRF-4467

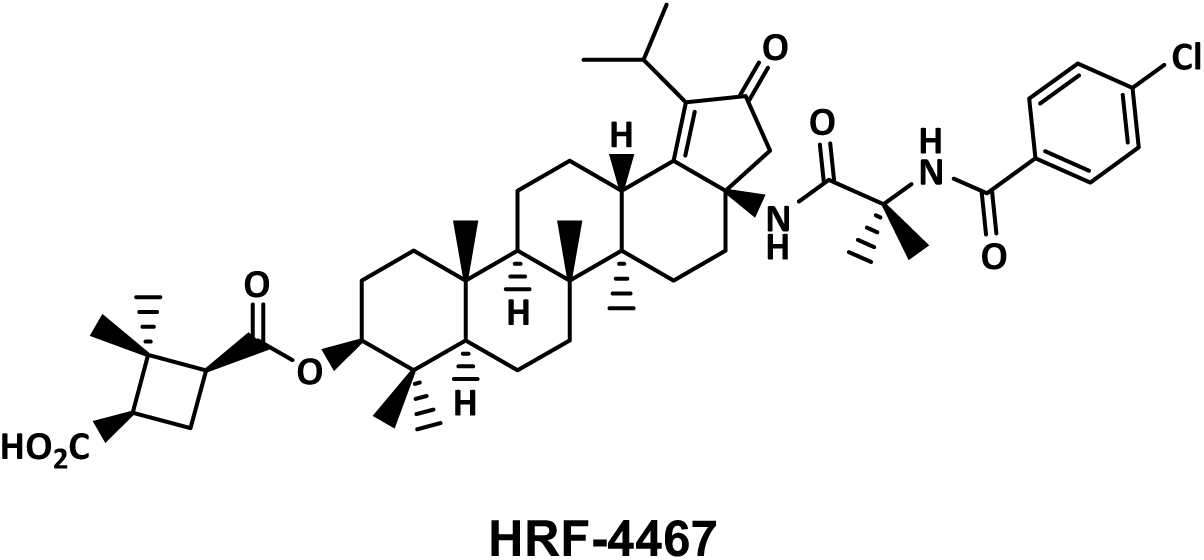

### US 2017/0008921

### Example 1 [0264-0292, 0398-0401]

Total of 20 steps from commercial available starting materials. Convergent synthesis with the longest sequence of 14 steps from betulin in 4.1% overall yield requiring ∼ 660 g of betulin for 50 g (61 mmol). The synthesis of (1*S*,3*R*)-3-(benzyloxycarbonyl)-2,2-dimethylcyclobutanecarboxylic acid (C-3 intermediate) requires 5 steps from (-)-verbenone in 24% overall yield; overall 9 steps and 5.2% yield from (-)-verbenone to HRF-4467 requiring ∼ 180 g (-)-verbenone. The application included the synthesis of the C-28 intermediate 2-((*t*-butoxycarbonyl)amino)-2-methylpropanoic acid that is commercially available from a number of sources (∼ 65 g needed).

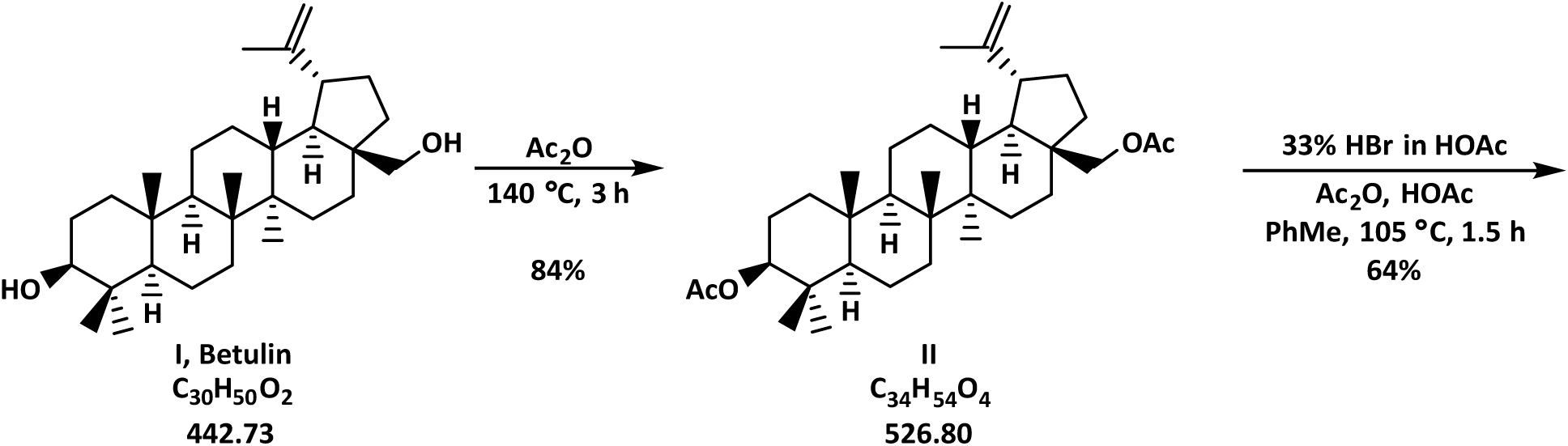

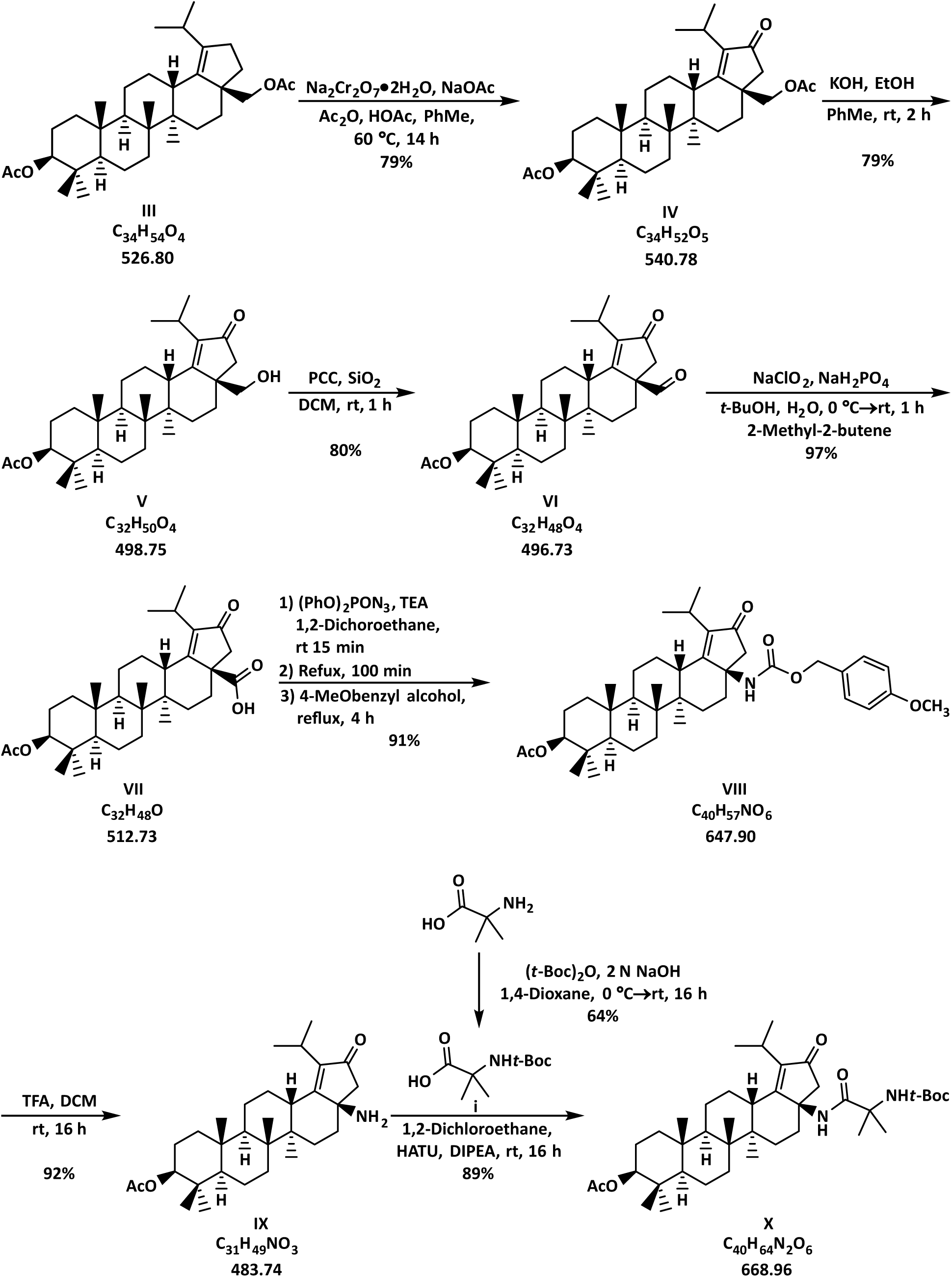

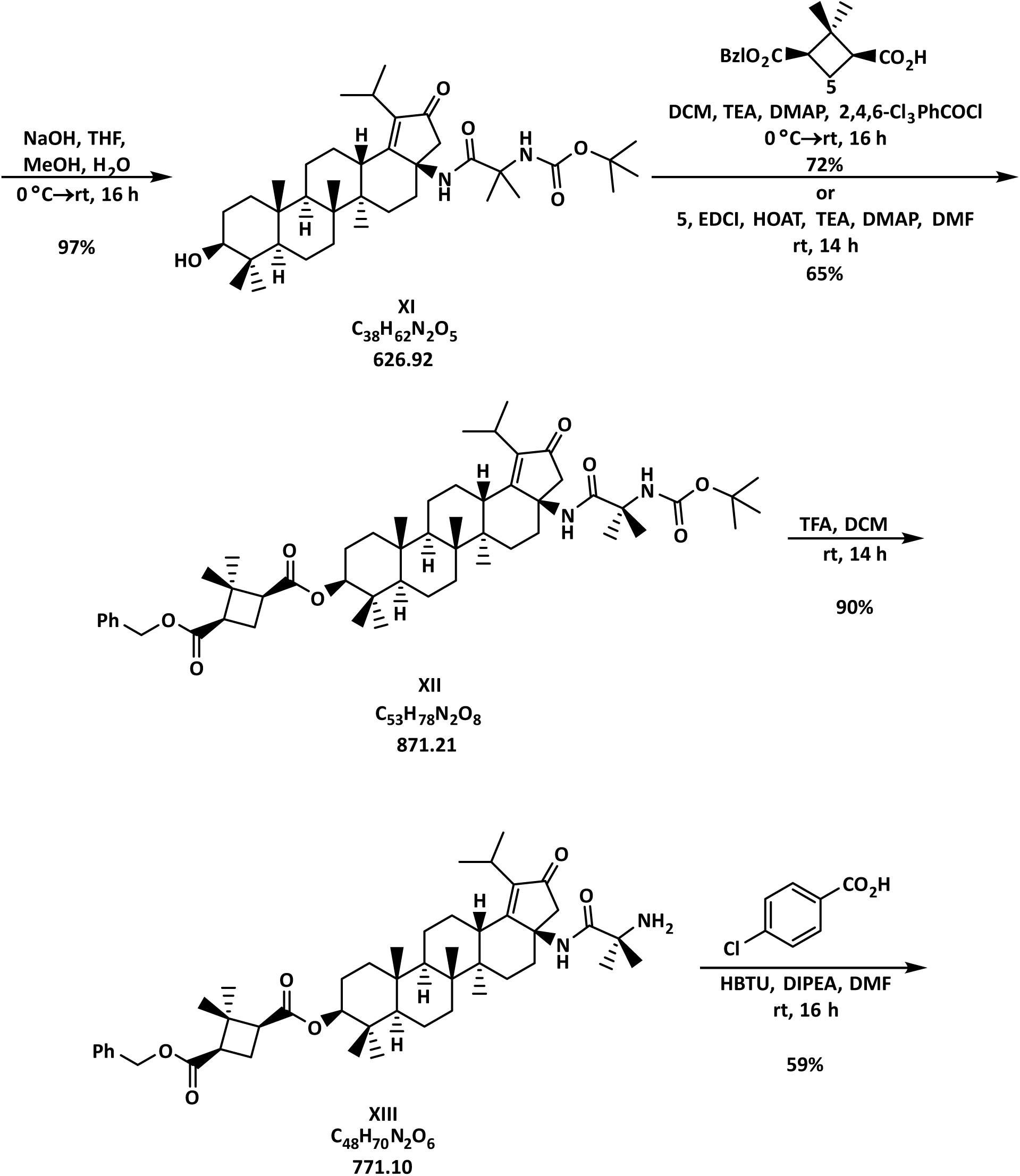

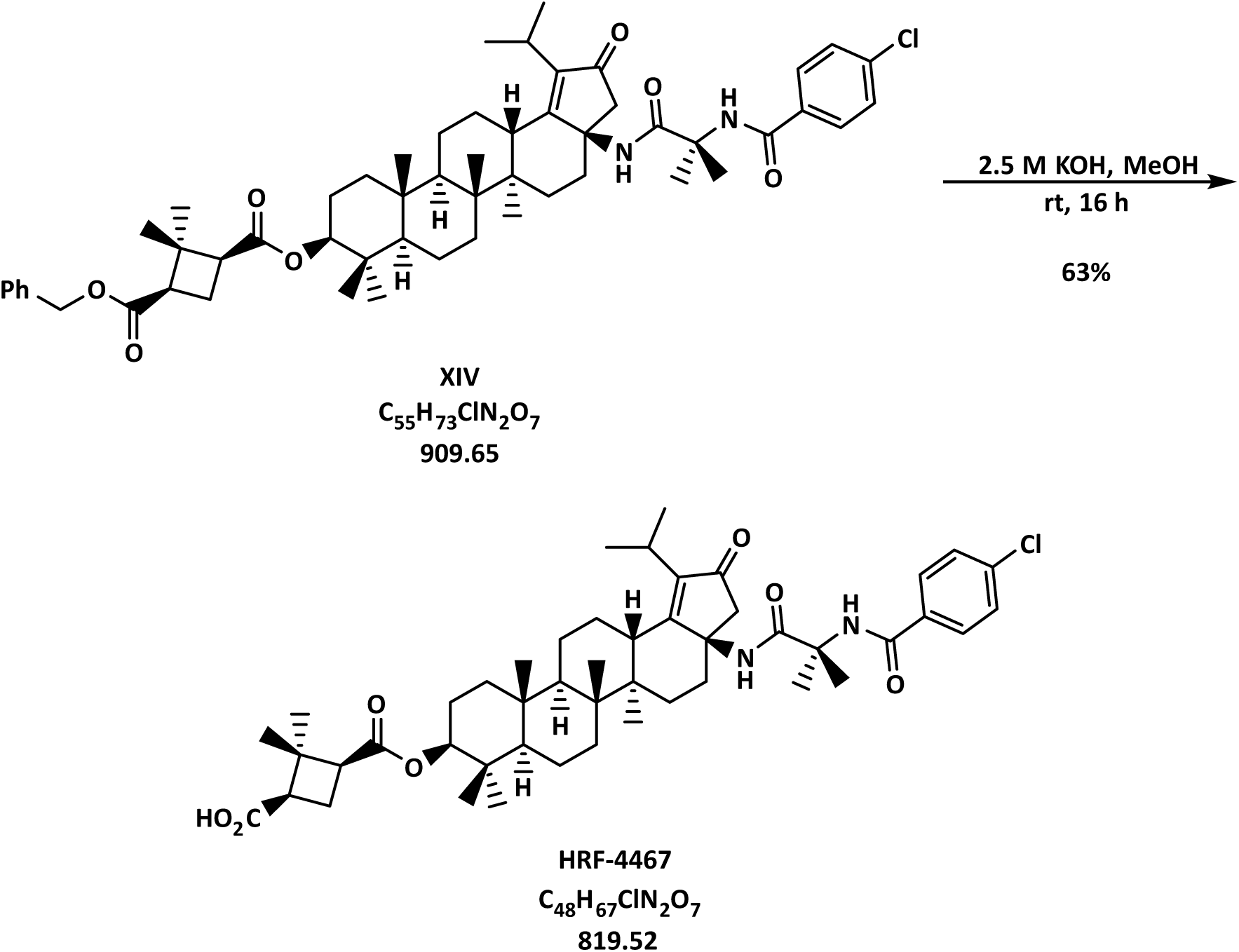

### Experimental Data for the Synthesis of HRF-4467

Step 1: Synthesis of ((1*R*,3a*S*,5a*R*,5b*R*,7a*R*,9*S*,11a*R*,11b*R*,13a*R*,13b*R*)-9-Acetoxy-5a,5b,8,8,11a-pentamethyl-1-(prop-1-en-2-yl)icosahydro-3a*H*-cyclopenta[a]chrysen-3a-yl)methyl Acetate (II): Betulin (**I**, 400 g, 0.904 mol, 1.0 eq) and Ac_2_O (3.4 L) were heated at 140 °C for about 3 h. TLC indicated starting material was consumed and the desired product was observed. The reaction mixture was cooled to 0 °C and filtered. The filter cake was washed with water (2 L) and dried *in vacuo* providing **II** (400 g, 84%) as an off-white solid: ^1^H NMR (300 MHz, CDCl_3_) ◻ 4.68 (d, 1H), 4.59 (s, 1H), 4.50-4.43 (m, 1H), 4.25 (d, *J* = 11.1 Hz, 1H), 3.85 (d, *J* = 11.1 Hz, 1H), 2.50-2.40 (m. 1H), 2.07 (s, 3H), 2.04 (s, 3H), 2.01-1.71 (m, 4H), 1.70-1.62 (m, 4H), 1.68 (s, 3H), 1.61-1.43 (m, 4H), 1.43-1.36 (m, 4H), 1.33-1.18 (m, 3H), 1.18-1.09 (m, 1H), 1.08-0.94 (m, 3H), 1.03 (s, 3H), 0.97 (s, 3H), 0.88-0.75 (m, 10H).

Step 2. Synthesis of ((3a*S*,5a*R*,5b*R*,7a*R*,9*S*,11a*R*,11bR,13aS)-9-Acetoxy-1-isopropyl-5a,5b,8,8,11a-pentamethyl-2,3,4,5,5a,5b,6,7,7a,8,9,10,11,11a,11b,12,13,13a-octadecahydro-3a*H*-cyclopenta[a]chrysene-3a-yl)methyl Acetate (III): HBr in HOAc (800 mL, 33%) was added to a suspension of **II** (400 g, 0.76 mol, 1.0 eq) in toluene (800 mL), Ac_2_O (800 mL), and HOAc (800 mL) pre-heated at 105 °C. The reaction mixture was stirred and heated at this temperature for about 1.5 h. After cooling to rt, NaOAc (480 g) was added and the resulting reaction mixture was concentrated *in vacuo* to dryness. The residue was taken up in DCM (1200 mL) and the organic phase was washed with water (2 x 500 mL), dried (Na_2_SO_4_), filtered, and concentrated *in vacuo*. The residue was recrystallized from 95% EtOH and DCM affording **III** (256 g, 64%) as a white solid: ^1^H NMR (300 MHz, CDCl_3_) ◻ 4.52-4.45 (m, 1H), 4.03 (d, *J* = 10.8 Hz, 1H), 3.98 (d, *J* = 10.8 Hz, 1H), 3.19-3.08 (m, 1H), 2.46-2.38 (m, 1H), 2.28-2.22 (m, 2H), 2.05 (s, 3H), 2.04 (s, 3H), 2.01-1.83 (m, 2H), 1.78-1.63 (m, 6H), 1.57-144 (m, 3H), 1.43-1.08 (m, 8H), 1.06 (s, 3H), 1.02-0.88 (m, 12H), 0.84 (s, 3H), 0.83 (s, 3H), and 0.78 (m, 1H).

Step 3: Synthesis of ((3a*R*,5a*R*,5b*R*,7a*R*,9*S*,11a*R*,11b*R*,13aS)-9-Acetoxy-1-isopropyl-5a,5b,8,8,11a-pentamethyl-2-oxo-2,3,4,5,5a,5b,6,7,7a,8,9,10,11,11a,11b,12,13,13a-octadecahydro-3a*H*-cyclopenta[a]chrysen-3a-yl)methyl Acetate (IV): To a rt solution of **III** (100 g, 0.190 mol, 1.0 eq) in toluene (1280 mL) was added NaOAc (88.96 g, 1.08 mol, 5.7 eq), Na_2_Cr_2_O_7_·2H_2_O (67.9 g, 0.228 mol, 1.2 eq), Ac_2_O (414 mL), and AcOH (1700 mL) and heated at 60 °C for about 14 h. TLC indicated starting material was consumed and the desired product was observed. After cooling to rt, the reaction mixture diluted with water (500 mL) and extracted with EtOAc (1000 mL). The organic phase was washed successively with saturated NaHCO_3_ (1 x 500 mL) and brine (2 x 200 mL). The organic layer was dried (Na_2_SO_4_), filtered, and concentrated *in vacuo*. The residue was triturated with MeOH and the solids that formed were collected by filtration and dried *in vacuo* to obtain **IV** (81 g, 79%) as a white solid: ^1^H NMR (300 MHz, CDCl_3_) ◻ 4.47 (dd, *J* = 10.2, 6.0 Hz, 1H), 4.31 (d, *J* = 10.8 Hz, 1H), 4.03 (d, *J* = 10.8 Hz, 1H), 3.22-3.12 (m, 1H), 2.85 (dd, *J* = 12.3, 3.3 Hz, 1H), 2.36 (d, J = 18.6 Hz, 1H), 2.03 (s, 3H), 1.97 (s, 3H), 1.93-1.88 (m, 2H), 1.88-1.62 (m, 6H), 1.61-1.28 (m, 8H), 1.27-1.22 (m, 1H), 1.21-1.12 (m, 9H), 1.09-0.97 (m, 1H), 0.91 (s, 3H), 0.90 (s, 3H), 0.83 (s, 3H), 0.82 (s, 3H) and 0.77-0.75 (m, 1H); ESI-MS *m*/*z* 563.4 [M + Na]^+^.

Step 4: Synthesis of (3a*R*,5a*R*,5b*R*,7a*R*,9*S*,11a*R*,11b*R*,13a*S*)-3a-(Hydroxymethyl)-1-isopropyl-5a,5b,8,8,11a-pentamethyl-2-oxo-3,3a,4,5,5a,5b,6,7,7a,8,9,10,11,11a,11b,12,13,13a-octadecahydro-2*H*-cyclopenta[a]chrysen-9-yl Acetate (V): To a rt solution of **IV** (70 g., 0.129 mol, 1.0 eq) in EtOH (2 L) and toluene (2 L) was added KOH (8.72 g, 0.155 mol, 1.2 eq) and stirred at rt for about 2 h. TLC indicated starting material was consumed and the desired product was observed. The reaction mixture was neutralized with aqueous 1 N HCl to pH 7.0 and concentrated *in vacuo* to dryness. The obtained residue was taken up in water (200 mL) and a small amount of acetone (20 mL). The precipitates formed were collected by filtration, washed with water, and dried *in vacuo* to obtain **V** (51 g, 79%) as a white solid: ^1^H NMR (300 MHz, CDCl_3_) δ 4.49 (dd, *J* = 10.5, 6.0 Hz, 1H), 3.73 (d, *J* = 10.5 Hz, 1H), 3.67 (d, *J* = 10.5 Hz, 1H), 3.25-3.14 (m, 1H), 2.78 (dd, *J* = 12.3, 3.0 Hz, 1H), 2.43 (d, *J* = 18.6 Hz, 1H), 2.05 (s, 3H), 2.02-1.65 (m, 8H), 1.60-1.25 (m, 8H), 1.24-1.17 (m, 7H), 1.13 (s, 3H), 1.12-0.97 (m. 1H), 0.94 (s, 3H), 0.92 (s, 3H), 0.86 (s, 3H), 0.85 (s, 3H), 0.80 (m, 1H); ESI-MS *m*/*z* 521.3 [M + Na]^+^.

Step 5: Synthesis of (3a*R*,5a*R*,5b*R*,7a*R*,9*S*,11a*R*,11b*R*,13a*S*)-3a-Formyl-1-isopropyl-5a,5b,8,8,11a-pentamethyl-2-oxo-3,3a,4,5,5a,5b,6,7,7a,8,9,10,11,11a,11b,12,13,13a-octadecahydro-2*H*-cyclopenta[a]chrysen-9-yl Acetate (VI): To a rt solution of **V** (52.0 g, 0.104 mol, 1.0 eq) in DCM (2 L) was added PCC (67.5 g., 0.313 mol, 3.0 eq) and silica gel (100-200 mesh, 67.5 g). The reaction mixture was stirred rt for about 1 h. TLC indicated starting material was consumed and the desired product was observed. The reaction mixture was diluted with water (50 mL) and extracted with DCM. The combined organic layers were washed with saturated NaHCO_3_, dried (Na_2_SO_4_), and concentrated *in vacuo* to give a crude product that was triturated with EtOH. The solids were filtered and dried *in vacuo* providing **VI** (41.4 g, 80%) as a white solid: ^1^H NMR (300 MHz, CDCl_3_) δ 9.31 (s, 1H), 4.52-444 (m, 1H), 3.32-3.18 (m, 1H), 2.60-2.50 (m, 1H), 2.43-2.33 (m, 2H), 2.12-2.0 (m, 2H), 2.05 (s, 3H), 2.0-1.80 (m, 2H), 1.80-1.65 (m, 3H), 1.53-1.18 (m, 15H), 1.12-1.0 (m, 2H), 1.03 (s, 3H), 0.98-0.75 (m, 12H).

Step 6: Synthesis of (3a*R*,5a*R*,5b*R*,7a*R*,9*S*,11a*R*,11b*R*,13a*S*)-9-Acetoxy-1-isopropyl-5a,5b,8,8,11a-pentamethyl-2-oxo-2,3,4,5,5a,5b,6,7,7a,8,9,10,11,11a,11b,12,13,13a-octadecahydro-3a*H*-cyclopenta[a]chrysene-3a-carboxylic Acid (VII): To an ice-cooled solution of **VI** (33.0 g. 66.5 mmol, 1.0 eq) in *t*-butanol (330 mL), THF (500 mL), and 2-methyl-2-butene (60 mL) was added slowly a solution of NaClO_2_ (71.9 g, 798 mmol, 12.0 eq) in water (385 mL) followed by a solution of NaH_2_PO_4_ (79.8 g, 665 mmol, 10.0 eq) in water (390 mL) over 15 min. After stirring at 0 °C for about 10 min, the reaction mixture was warmed to rt and stirred for about 1 h. TLC indicated starting material was consumed and the desired product was observed. The reaction mixture was diluted with water (100 mL) and extracted with EtOAc (3 x 500 mL). The combined organic extracts were dried (Na_2_SO_4_), filtered, and concentrated *in vacuo*. The residue was triturated with *n*-hexane, the solids formed were collected by filtration, and dried *in vacuo* to obtain **VII** (33.1 g, 97.3%) as a white solid: ^1^H NMR (300 MHz, CDCl_3_) δ 4.49 (dd, *J* = 10.2, 5.7 Hz, 1H), 3.27-3.18 (m, 1H), 2.78-2.71 (m, 1H), 2.58 (d, *J* = 18.9 Hz, 1H), 2.50-2.43 (m, 1H), 2.19 (d, J = 18.6 Hz, 1H), 2.05 (s, 3H), 2.02-1.82 (m, 3H), 1.81-1.51 (m, 5H), 1.51-1.25 (m, 6H), 1.22 (d, *J* = 1.5 Hz, 3H), 1.20 (d, *J* = 1.5 Hz, 3H), 1.17-1.09 (m, 1H), 1.05 (s, 3H), 1.03-0.98 (m, 1H), 0.94 (s, 3H), 0.91 (s, 3H), 0.85 (s, 3H), 0.84 (s, 3H), 0.80 (m, 1H); ESI-MS *m*/*z* 535.42 [M+Na]^+^.

Step 7: Synthesis of (3a*R*,5a*R*,5b*R*,7a*R*,9*S*,11a*R*,11b*R*,13a*S*)-1-Isopropyl-3a-((((4-methoxybenzyl)oxy)carbonyl)amino)-5a,5b,8,8,11a-pentamethyl-2-oxo-3,3a,4,5,5a,5b,6,7,7a,8,9,10,11,11a,11b,12,13,13a-octadecahydro-2*H*-cyclopenta[a]chrysen-9-yl Acetate (VIII): To a rt solution of **VII** (33.0 g, 64.45 mmol. 1.0 eq) in DCE (500 mL) was added TEA (22.4 mL, 161 mmol. 2.5 eq) and (PhO)_2_PON_3_ (18.0 mL, 83.8 mmol, 1.3 eq). After 15 min at rt, the solution was heated to reflux for about 100 min after which TLC indicated complete conversion to the isocyanate. *p*-Methoxybenzyl alcohol (9.9 mL, 84 mmol. 1.3 eq) was added and reflux was continued for about 4 h. TLC indicated the isocyanate was consumed and the desired product was observed. The reaction mixture was concentrated *in vacuo* and the residue was purified by silica gel column chromatography using 0-3% MeOH in DCM gradient. The fractions containing the product were combined and concentrated *in vacuo* providing **VIII** (38.0 g, 91.1%) as a white solid: ^1^H NMR (300 MHz, CDCl_3_) δ 7.30 (d, *J* = 8.7 Hz, 2H), 6.87 (d, *J* = 8.7 Hz, 2H), 4.98 (s, 2H), 4.83 (s, 1H), 4.48 (dd, *J* = 10.5, 6.0 Hz, 1H), 3.80 (s, 3H), 3.22-3.0 (m, 1H), 2.82-2.58 (m, 2H), 2.55-2.20 (m, 2H), 2.05 (s, 3H), 1.98-1.60 (m, 7H), 1.58-1.30 (m, 7H), 1.28-1.12 (m, 8H), 1.07 (s, 3H), 0.92 (m, 6H), 0.85-0.78 (m, 7H); ESI-MS *m*/*z* 670.51 [M+Na]^+^.

Step 8: Synthesis of (3a*R*,5a*R*,5b*R*,7a*R*,9*S*,11a*R*,11b*R*,13a*S*)-3a-Amino-1-isopropyl-5a,5b,8,8,11a-pentamethyl-2-oxo-3,3a,4,5,5a,5b,6,7,7a,8,9,10,11,11a,11b,12,13,13a-octadecahydro-2*H*-cyclopenta[a]chrysen-9-yl Acetate (IX): To a chilled (0 °C) solution of **VIII** (38.0 g, 58.7 mmol. 1.0 eq) in DCM (320 mL) was added TFA (80 mL). The reaction mixture was allowed to stir at rt overnight. TLC indicated starting material was consumed and the desired product was observed. The reaction mixture was concentrated *in vacuo*, water (100 mL) was added and cooled to 0 °C. The pH was adjusted to 8.0 with saturated NaHCO_3_, and extracted with DCM (3 x 600 mL). The combined organic extracts were dried (Na_2_SO_4_), filtered, and concentrated *in vacuo*. The residue was purified by silica gel column chromatography by using a 0-3% MeOH in DCM gradient. The fractions containing the product were combined and concentrated *in vacuo* providing **IX** (26.0 g, 91.9%) as a white solid: ^1^H NMR (300 MHz, CDCl_3_) δ 4.48 (m, 1H), 3.20-3.05 (m, 1H), 2.33 (d, *J* = 18.6 Hz, 1H), 2.23 (d, *J* = 18.6 Hz, 1H), 2.05 (s, 3H), 1.98-1.72 (m, 4H), 1.72-1.50 (m, 7H), 1.46-1.26 (m, 5H), 1.26-1.0 (m, 11H), 0.93 (s, 3H), 0.91 (s, 3H), 0.86 (s, 3H), 0.85 (s, 3H), 0.80 (m, 1H).

**Step 9: Synthesis of 2-((*t*-Butoxycarbonyl)amino)-2-methylpropanoic Acid (**i) Method 1: To a rt solution of 2-amino-2-methylpropanoic acid (30.0 g, 291 mmol. 1.0 eq) in 1,4-dioxane (300 mL) at 0 °C was added 2 N NaOH solution (300 mL) followed by (*t*-Boc)_2_O (95.1 g, 436 mmol, 1.5 eq). The reaction mixture was allowed to stir at rt overnight. TLC indicated starting material was consumed and the desired product was observed. The volatiles were removed *in vacuo* and the remaining aqueous phase was diluted with water (50 mL), cooled to 0 °C, the pH adjusted to 5 with 1 N HCl, and extracted with DCM (3 x 300 mL). The combined organic extracts were washed with water (300 mL), brine (100 mL) solution, dried (Na_2_SO_4_), filtered, and concentrated *in vacuo*. The residue was stirred with *n*-hexane (300 mL) at rt for about 30 min. The solids obtained were filtered and dried *in vacuo* providing **i** (38.0 g, 64.4%) as a white solid.

Method 2: To a rt solution of 2-carboxypropan-2-aminium chloride (15.0 g, 146 mmol) in 1,4-dioxane (75 mL) were added 2 N NaOH (75 mL) and (*t*-Boc)_2_O (47.6 g, 218 mmol) at 0° C and stirred at rt for 12 h. TLC indicated starting material was consumed and the desired product was observed. The reaction mixture was washed with EtOAc (200 mL). The aqueous layer was acidified with 1 N HCl (pH 2-3) and extracted with DCM (2 x 200 mL). The combined organic extracts were washed with water, dried (Na_2_SO_4_), filtered, and concentrated *in vacuo*. The crude residue was purified by silica gel column chromatography eluting with 30% EtOAc in *n*-hexane to afford **i** (15.0 g, 50.74%) as an off white solid: ^1^H NMR (300 MHz, DMSO-*d*_6_) δ 12.18 (s, 1H), 7.05 (s, 1H), 1.36 (s, 9H), 1.29 (s. 6H); ESI-MS *m*/*z* 226.06 [M+Na]^+^.

**Step 10: Synthesis of (3a*R*,5a*R*,5b*R*,7a*R*,9*S*,11a*R*,11b*R*,13a*S*)-3a-(2-((*t*-Butoxycarbonyl)amino)-2-methylpropanamido)-1-isopropyl-5a,5b,8,8,11a-pentamethyl-2-oxo-3,3a,4.5,5a,5b,6,7,7a,8,9,10,11,11a,11b,12,13,13a-octadecahydro-2*H*-cyclopenta[a]chrysen-9-yl Acetate (X)**

Method 1: To a rt solution of **i** (4.539 g, 22.36, mmol, 1.2 eq) in DCE (200 mL) was added HATU (10.62 g, 27.95 mmol, 1.5 eq) followed by DIPEA (19.3 mL, 112 mmol. 6.0 eq). The reaction mixture was stirred at rt for about 30 min, then **IX** (9.00 g. 18.6 mmol. 1.0 eq) was added and stirred at rt overnight. TLC indicated starting material was consumed and the desired product was observed. The reaction mixture was concentrated *in vacuo*, diluted with water (90 mL) and extracted with DCM (3 x 135 mL). The combined organic extracts were washed with 0.5 N HCl (90 mL), water (90 mL), and brine (45 mL). The organic layer was dried (Na_2_SO_4_), filtered, and concentrated *in vacuo*. The residue was purified by silica gel column chromatography eluting with 0-2% MeOH in DCM gradient. The fractions containing the product were combined and concentrated *in vacuo* providing **X** (11.0 g, 88.7%) as an off-white solid: ^1^H NMR (300 MHz CDCl_3_) δ 4.91 (br s, 1H), 4.49 (dd, *J* = 10.5, 5.7 Hz, 1H), 3.20-3.08 (m, 1H), 2.86 (m, 1H), 2.68 (d, *J* = 18.6 Hz, 1H), 2.39-2.32 (m. 1H), 2.27 (d, *J* = 18.6 Hz, 1H), 2.05 (s, 3H), 1.98-1.86 (m, 2H), 1.84 (m, 1H), 1.81-1.52 (m, 6H), 1.49 (s, 3H), 1.47 (s, 3H), 1.42 (s, 9H), 1.39-1.34 (m, 3H), 1.29-1.19 (m, 7H), 1.18-1.13 (m, 1H), 1.17 (s, 3H), 1.1.0-1.01 (m, 2H), 0.92 (s, 3H), 0.91 (s, 3H), 0.856 (s, 3H), 0.85 (s, 3H), 0.80 (m, 1H); ESI-MS *m*/*z* 691.5 [M+Na]^+^.

Method 2: To a chilled (0 °C) solution of **i** acid (7.56 g., 37.2 mmol, 1.2 eq) in DMF (150 mL) was added EDCI (9.24 g, 48.3 mmol, 1.5 eq) followed by DMAP (11.8 g 96.8 mmol 3 eq). The reaction mixture was stirred at rt for about 30 min, then **IX** (step 8, 15.0 g, 31.0 mmol. 1.0 eq) was added and stirred at rt for about 4 h. TLC indicated starting material was consumed and the desired product was observed. The reaction mixture was diluted with ice water (450 mL) and white solid was obtained. The solid was filtered, dissolved in DCM, washed with water, and brine. The organic layer was dried (Na_2_SO_4_), filtered, and concentrated *in vacuo* providing **X** (17.5 g, 80%) as an off-white solid.

Step 11: Synthesis of *t*-Butyl (1-(((3a*R*,5a*R*,5b*R*,7a*R*,9*S*,11a*R*,11b*R*,13a*S*)-9-Hydroxy-1-isopropyl-5a,5b,8,8,11a-pentamethyl-2-oxo-2,3,4,5,5a,5b,6,7,7a,8,9,10,11,11a,11b,12,13,13a-octadecahydro-3a*H*-cyclopenta[a]chrysen-3a-yl)amino)-2-methyl-1-oxopropan-2-yl)carbamate (**XI)**: To a chilled (0 °C) solution of **X** (11.0 g, 16.4 mmol. 1.0 eq) in MeOH (110 mL), THF (55 mL), and water (28 mL) was added NaOH (6.58 g, 164 mmol, 10.0 eq). The mixture was removed from the ice bath and was stirred at rt overnight. TLC indicated starting material was consumed and the desired product was observed. The volatiles were removed *in vacuo*. The aqueous mixture obtained was diluted with water (165 mL) and extracted with DCM (3 x 165 mL). The combined organic extracts were washed with water (110 mL), brine (50 mL), dried (Na_2_SO_4_), filtered, and concentrated *in vacuo*. The residue was purified by silica gel column chromatography eluting with 0-3% MeOH in DCM gradient. The fractions containing the product were combined and concentrated *in vacuo* providing **XI** (10.0 g, 96.9%) as a yellow solid: ^1^H NMR (300 MHz, CDCl_3_): δ 7.0 (br s, 1H), 4.85 (br s, 1H), 3.28-3.08 (m, 2H), 2.86 (m, 1H), 2.68 (d, *J* = 18.6 Hz, 1H), 2.38-2.31 (m, 1H), 2.27 (d, *J* = 18.6 Hz, 1H), 1.97-1.73 (m, 4H), 1.70-1.65 (m, 3H), 1.64-1.53 (m, 3H), 1.49 (s, 3H), 1.46 (s, 3H), 1.42 (s, 9H), 1.40-1.25 (m, 5H), 1.25 (s, 3H), 1.22 (s, 3H), 1.17 (s, 3H), 1.10-1.02 (m, 1H), 0.97 (s, 3H), 0.94 (s, 3H), 0.89 (s, 3H), 0.77 (s, 3H), 0.75-0.68 (m, 1H); ESI-MS *m*/*z* 649.5 [M+Na]^+^.

**Step 12: Synthesis of 1-Benzyl 3-((3a*R*,5a*R*,5b*R*,7a*R*,9*S*,11a*R*,11b*R*,13a*S*)-3a-(2-((*t*-Butoxycarbonyl)amino)-2-methylpropanamido)-1-isopropyl-5a,5b,8,8,11a-pentamethyl-2-oxo-3,3a,4,5,5a,5b,6,7,7a,8,9,10,11,11a,11b,12,13,13a-octadecahydro-2*H*-cyclopenta[a]chrysen-9-yl) (1*R*,3*S*)-2,2-Dimethylcyclobutane-1,3-dicarboxylate (XII)**

Method 1: To a chilled (0 °) solution of **XI** (10.0 g, 16.0 mmol, 1.0 eq) in DCM (100 mL) at under nitrogen was added TEA (11.1 mL, 79.8 mmol, 5.0 eq), DMAP (0.969 g, 7.98 mmol, 0.5 eq), (1*S*,3*R*)-3-((benzyloxy)carbonyl)-2,2-dimethylcyclobutane-1-carboxylic acid **5** (6.27 g, 23.9 mmol, 1.5 eq, see below for preparation), and 2,4,6-trichlorobenzoyl chloride (4.98 mL, 31.9 mmol, 2.0 eq). The mixture was removed from the ice bath and was stirred at rt overnight. TLC indicated the starting material was consumed and the desired product was observed. The reaction mixture was concentrated *in vacuo*, diluted with water (100 mL) and extracted with DCM (3 × 100 mL). The combined organic extracts were washed with 0.5 N HCl (100 mL), water (100 mL), brine (50 mL), dried (Na_2_SO_4_), filtered, and concentrated *in vacuo*. The residue obtained was purified by silica gel column chromatography eluting with 0-10% MeOH in DCM gradient. The fractions containing the product were combined and concentrated *in vacuo* providing **XII** (10.0 g, 71.9%) as an off-white solid: ^1^H NMR (300 MHz, CDCl_3_) δ 7.38-7.32 (m, 5H), 6.96 (br s, 1H), 5.15, 5.09 (q, *J* = 12.3 Hz, 2H), 4.84 (br s, 1H), 4.45 (dd, *J* = 11.1, 4.5 Hz, 1H), 3.20-3.08 (m, 1H), 2.88-2.58 (m, 5H), 2.40-2.33 (m, 1H), 2.27 (d, *J* = 18.6 HZ, 1H), 2.09-2.02 (m, 1H), 2.0-1.82 (m, 3H), 1.81-1.70 (m, 3H), 1.65-1.54 (m, 4H), 1.49 (s, 3H), 1.46 (s, 3H), 1.42 (s, 9H), 1.40-1.30 (m, 3H), 1.34 (s, 3H), 1.30-1.17 (m, 8H), 1.14 (s, 3H), 1.11-1.0 (m, 1H), 0.97 (s, 3H), 0.93 (s, 3H), 0.91 (s, 3H), 0.86 (s, 3H), 0.85 (s, 3H), 0.79 (m, 1H). Method 2: To a chilled (0 °) solution of **5** (0.54 g, 3.89 mmol, 1.5 eq) in DMF (20 mL) under nitrogen were added EDCI (0.99 g, 5.2 mmol, 2 eq), HOBT (0.52 g, 3.9 mmol, 1.5 eq), DMAP (0.15 g, 1.3 mmol. 0.5 eq), and TEA (1.08 ml 7.78 mmol. 3 eq) and stirred for about 30 min, after which **XI** (2.0 g, 2.6 mmol, 1.0 eq) was added. The reaction mixture was stirred at rt for about 14 h. TLC indicated starting material was consumed and the desired product was observed. The reaction mixture was quenched with ice cold water and filtered. The solids obtained were dissolved in DCM, washed with NaHCO_3_, water, brine, dried (Na_2_SO_4_), filtered, and concentrated *in vacuo* to give a crude compound that was purified by flash silica gel column chromatography (100-200 mesh) eluting with 2% MeOH in DCM. The fractions containing product were pooled and concentrated *in vacuo* providing **XII** (1.5 g, 65%) as an off-white solid.

Step 13: Synthesis of 1-((3a*R*,5a*R*,5b*R*,5b*R*,9*S*,11a*R*,11b*R*,13a*S*)-3a-(2-Amino-2-methylpropanamido)-1-isopropyl-5a,5b,8,8,11a-pentamethyl-2-oxo-3,3a,4,5,5a,5b,6,7,7a,8,9,10,11,11a,11b,12,13,13a-octadecahydro-2*H*-cyclopenta[a]chrysen-9-yl) 3-Benzyl (1*S*,3*R*)-2,2-Dimethylcyclobutane-1,3-dicarboxylate (XIII): To a rt solution of **XII** (10.0 g, 11.45 mmol, 1.0 eq) in DCM (80 mL) was added TFA (20 mL). The reaction mixture was stirred at rt for about 14 h. TLC indicated starting material was consumed and the desired product was observed. The reaction mixture was concentrated *in vacuo*, cooled to 0 °C, the pH adjusted to 8.0 with saturated NaHCO_3_ and extracted with DCM (3 × 100 mL). The combined organic extracts were dried (Na_2_SO_4_), filtered, and concentrated *in vacuo*. The residue was purified by silica gel column chromatography eluting with 0-5% MeOH in DCM gradient. The fractions containing the product were combined and concentrated *in vacuo* to give **XIII** (8.0 g, 90%) as an off-white solid: ^1^H NMR (300 MHz, CDCl_3_) δ 7.99 (br s, 1H), 7.38-7.32 (m, 5H), 5.15, 5.09 (q, *J* = 12.3 Hz, 2H), 4.45 (dd, *J* = 11.1, 4.5 Hz, 1H), 3.20-3.09 (m, 1H), 2.89-2.61 (m, 5H), 2.43-2.35 (m, 1H), 2.30 (d, *J* = 18.6 Hz, 1H), 2.10-1.92 (m, 3H), 1.90-1.65 (m, 4H), 1.53-1.40 (m, 4H), 1.40-1.30 (m, 12H), 1.27-1.15 (m, 8H), 1.12 (s, 3H), 1.09-1.01 (m, 1H), 0.96 (s, 3H), 0.94 (s, 3H), 0.91 (s, 3H), 0.86 (s, 3H), 0.85 (s, 3H), 0.79 (m, 1H); ESI-MS *m*/*z* 771.6 [M+1]^+^.

Step 14: Synthesis of (3a*R*,5a*R*,5b*R*,7a*R*,9*S*,11a*R*,11b*R*,13a*S*)-3a-(2-(4-Chlorobenzamido)-2-methylpropanamido)-1-isopropyl-5a,5b,8,8,11a-pentamethyl-2-oxo-3,3a,4,5,5a,5b,6,7,7a,8,9,10,11,11a,11b,12,13,13a-octadecahydro-2*H*-cyclopenta[a]chrysen-9-yl (1*S*,3*R*)-2,2-Dimethyl-3-(2-phenylacetoxy)cyclobutane-1-carboxylate (XIV): To a rt solution of 4-chlorobenzoic acid (0.304 g, 1.94 mmol, 1.5 eq) in DMF (10 mL) was added HBTU (0.737 g, 1.94 mmol, 1.5 eq) followed by DIPEA (1.55 mL, 9.07 mmol, 7.0 eq). The reaction mixture was stirred at rt for about 30 min, then **XIII** (1.00 g, 1.30 mmol, 1.0 eq) was added and stirred at rt overnight. TLC indicated starting material was consumed and the desired product was observed. The reaction mixture was diluted with water (150 mL) and extracted with EtOAc (3 x 50 mL). The combined organic extracts were washed with water (50 mL), brine (50 mL), dried (Na_2_SO_4_), filtered, and concentrated *in vacuo*. The residue was purified by silica gel column chromatography eluting with 0-5% MeOH in DCM gradient. The fractions containing the expected product were combined and concentrated *in vacuo* providing **XIV** (0.700 g, 59.3%) as a white solid: ^1^H NMR (300 MHz, CDCl_3_) δ 7.71 (d, *J* = 8.7 Hz, 2H), 7.41 (d, *J* = 8.4 Hz, 2H), 737-7.31 (m, 5H), 7.09 (br s, 1H), 6.82 (br s, 1H), 5.14, 5.08 (q, *J* = 12.3 Hz, 2H), 4.43 (dd, *J* = 11.4, 4.8 Hz, 1H), 3.21-3.10 (m, 1H), 2.85-2.72 (m, 3H), 2.70-2.57 (m, 2H), 2.37-2.23 (m, 2H), 2.08-1.72 (m, 6H), 1.68 (s, 3H), 1.66 (s, 3H), 1.62-1.37 (m, 6H), 1.34 (s, 3H), 1.32-1.28 (m, 2H), 1.28-1.16 (m, 8H), 1.16-106 (m, 1H), 1.03 (s, 3H), 0.95 (s, 3H), 0.93 (s, 3H), 0.86 (s, 3H), 0.84 (s, 3H), 0.83 (s, 3H), 0.82-0.78 (m, 1H); ESI-MS *m*/*z* 931.5 [M+Na]^+^.

Step 15: Synthesis of (1*R*,3*S*)-3-((((3a*R*,5a*R*,5b*R*,7a*R*,9*S*,11a*R*,11b*R*,13a*S*)-3a-(2-(4-Chlorobenzamido)-2-methylpropanamido)-1-isopropyl-5a,5b,8,8,11a-pentamethyl-2-oxo-3,3a,4,5,5a,5b,6,7,7a,8,9,10,11,11a,11b,12,13,13a-octadecahydro-2*H*-cyclopenta[a]chrysen-9-yl)oxy) carbonyl)-2,2-dimethylcyclobutane-1-carboxylic Acid, HRF-4467: To a rt solution of **XIV** (0.700 g, 0.769 mmol, 1.0 eq) in MeOH (15 mL) and THF (15 mL) was added 2.5 N KOH (2.2 mL 5.4 mmol, 7.0 eq). The reaction mixture was stirred at rt for overnight. TLC indicated starting material was consumed and the desired product was observed. The organic phase was concentrated *in vacuo*, the resulting aqueous phase was diluted with water (15 mL), cooled to 0 °C, the pH adjusted to 5.0 with 1 N HCl, and extracted with DCM (3 x 75 mL). The combined organic extracts were washed with water (50 mL), dried (Na_2_SO_4_), filtered, and concentrated *in vacuo*. The residue was purified by silica gel column chromatography eluting with 0-5% MeOH in DCM gradient. The fractions containing the product were combined and concentrated *in vacuo* to give a solid. To this solid, ACN (10 mL) was added and heated to reflux for about 30 min. The mixture was cooled to 0 °C, solid was filtered, washed with *n*-hexane (10 mL), and dried *in vacuo* providing **HRF-4467** (0.40 g, 63%) as a white solid; ^1^H NMR (300 MHz, CDCl_3_) δ 7.72 (d, *J* = 8.4 Hz, 2H), 7.42 (d, *J* = 8.4 Hz, 2H), 7.09 (s, 1H), 6.77 (s, 1H), 4.46 (dd, *J* = 11.1, 4.5 Hz, 1H), 3.22-3.11 (m, 1H), 2.86-2.76 (m, 3H), 2.71-2.53 (m, 2H), 2.38-2.25 (m, 2H), 2.10-2.0 (m, 1H), 1.98-1.73 (m, 5H), 1.69 (s, 3H), 1.68 (s, 3H), 1.65-1.40 (m, 6H), 1.37 (s, 3H), 1.34-1.30 (m, 2H), 1.28-1.18 (m, 8H), 1.16-0.99 (m, 1H), 1.06 (s, 3H), 1.04 (s, 3H), 0.94 (s, 3H), 0.88 (s, 3H), 0.86 (s, 3H), 0.85 (s, 3H), 0.84-0.78 (m, 1H); ESI-MS *m*/*z* 841.5 [M+Na]^+^; HPLC 97.93%.

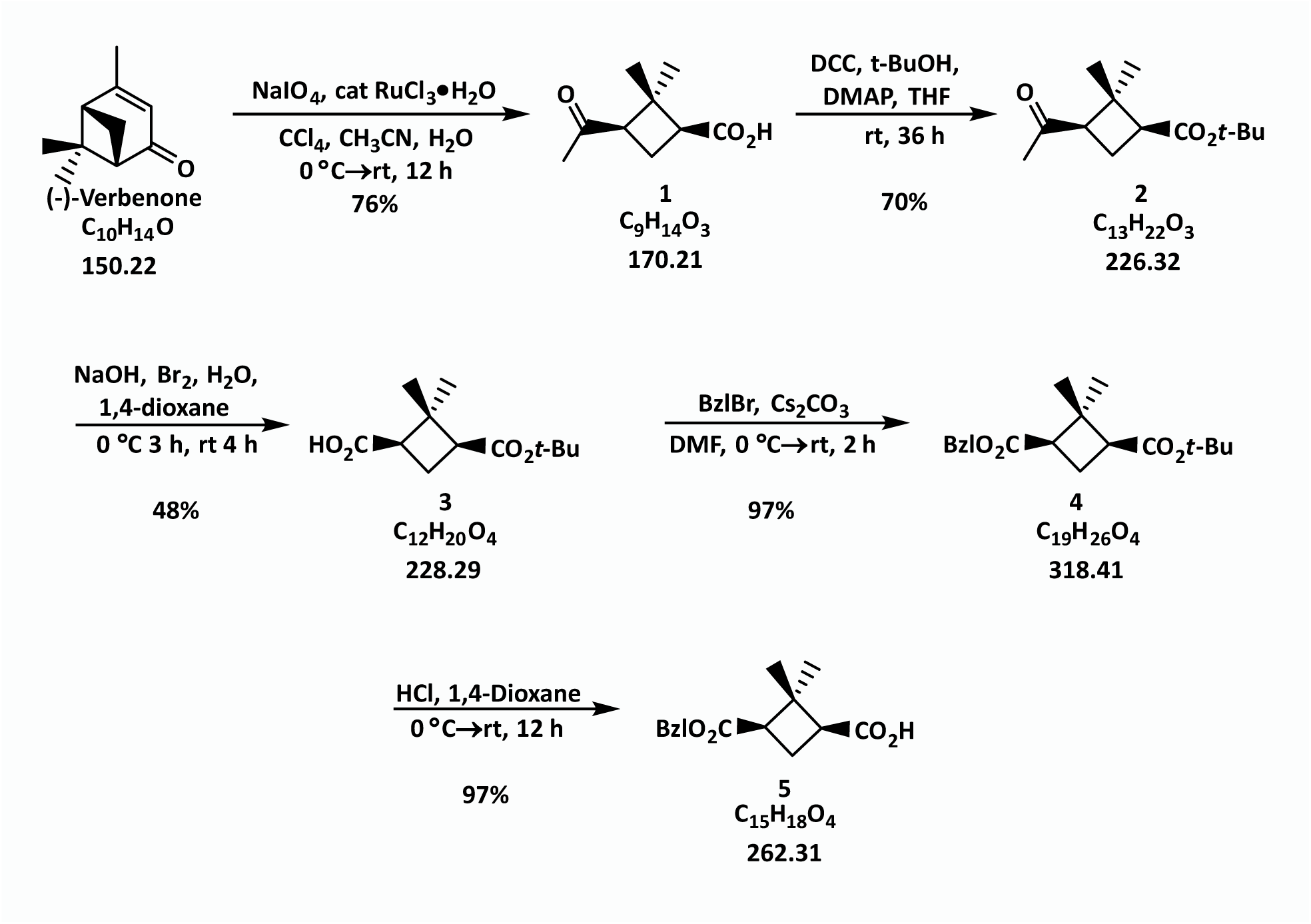

**Synthesis of (1*S*,3*R*)-3-Acetyl-2,2-dimethylcyclobutanecarboxylic Acid** (**1**): To a stirred solution of (-)-verbenone (10.0 g, 66.6 mmol) in CCl_4_:CH_3_CN:H_2_O (140 mL) were added NaIO_4_ (56.9 g, 266.3 mmol) followed by RuCl_3_·H_2_O (catalytic) at 0 ^0^C and allowed to stir at rt for about 12 h. After completion of the reaction (TLC), the reaction mixture was diluted with EtOAc (about 200 mL), filtered through celite, and the organic layer was separated. The aqueous layer was extracted with EtOAc (2 × 100 mL) and the combined organic layers dried (Na_2_SO_4_), and concentrated *in vacuo*. The resulting crude solid was stirred in hexane, filtered, and dried *in vacuo* providing 8.56 g (76%) of **1**: mp 109.5-120.7 ^0^C; ^1^H NMR (300 MHz, CDCl_3_) δ 2.91-2.77 (m, 2H), 2.63 (q, *J* = 9 Hz, 1H), 2.07 (s, 3H), 1.86-1.95 (m, 1H), 1.40 (s, 3H), 0.97 (s, 3H); ESI-MS *m*/*z* [M+1]^+^ 171 (10%), [M+Na]^+^ 193 (72%); IR (KBr, cm ^1^) 3218, 1737, 1694, 1467, 1368, 1283, 1174, 1080, 836, 703.

**Synthesis of (1*S*,3*R*)-*t*-Butyl 3-Acetyl-2,2-dimethylcyclobutanecarboxylate** (**2**): To a stirred ice cooled solution of acid **1** (16.0 g, 94.1 mmol) in THF (160 mL) were added DMAP (1.15 g, 9.41 mmol) and DCC (23.3 g, 11.3 mmol) followed by dropwise addition of *t*-butyl alcohol (27.6 mL, 290 mmol). The reaction mixture was stirred at rt for 36 h. After completion of the reaction (monitored by TLC), the reaction mixture was diluted with EtOAc and filtered through a celite. The filter cake was washed with EtOAc. The filtrate was concentrated *in vacuo* and the residue purified by silica gel chromatography (100-200 mesh, eluting with 10% EtOAc in hexane) to afford 15.0 (70%) of **2** as a solid: ^1^H NMR (300 MHz, CDCl_3_) δ 2.86-2.74 (m, 1H), 2.70-2.50 (m, 2H), 2.04 (s, 3H), 1.89-1.78 (m, 1H), 1.42, 1.40 (2s, 12H), 0.91 (s, 3H); ESI-MS *m*/*z* [M+Na]^+^ 249 (100%).

**Synthesis of (1*R*,3*S*)-3-(*t*-Butoxycarbonyl)-2,2-dimethylcyclobutanecarboxylic Acid** (**3**): To a chilled (0 ^0^C) stirred solution of **2** (15.0 g, 66.4 mmol) in 1,4-dioxane (1450 mL) was added dropwise an aqueous solution of NaOBr [920 mL, prepared from the dropwise addition of bromine (19.0 mL, 369 mmol) to a chilled (0 ^0^C) of NaOH (57.0 g, 1430 mmol) in H_2_O (910 mL)] over 3 h and stirred at rt for an additional 4 h. After completion of the reaction (TLC), the reaction mixture was washed with methyl *t*-butyl ether. The aqueous layer was adjusted to pH 2-3 with 1 N HCl and extracted with EtOAc. The organic layer was washed with water and brine, dried (Na_2_SO_4_), and concentrated *in vacuo* providing **3** (7.20 g, 48%) as an off white solid: mp 119.1-123.0 0 ^0^C; ^1^H NMR (300 MHz, CDCl_3_) δ 2.83-2.68 (m, 2H), 2.59-2.48 (m, 1H), 2.08-1.97 (m, 1H), 1.44 (s, 9H), 1.34 (s, 3H), 1.06 (s, 3H); IR (KBr, cm^−1^) 3207, 2873, 1731, 1694, 1472, 1462, 1371, 1312, 1286, 1251, 1179, 1157, 1108, 1090, 1017, 904, 846, 742, 721, 620; ESI-MS *m*/*z* [M+Na]^+^ 251 (100%).

**Synthesis of (1*R*,3*S*)-1-Benzyl 3-*t*-Butyl 2,2-Dimethylcyclobutane-1,3-dicarboxylate** (**4**): A chilled (0 ^0^C) stirred mixture of acid **3** (0.200 g, 0.876 mmol) and Cs_2_CO_3_ (0.371 g, 1.14 mmol) in DMF (5 mL) under nitrogen was stirred for 30 min, after which benzyl bromide (0.11 mL, 0.93 mmol) was added dropwise. The ice bath was removed and the reaction mixture was stirred for about 2 h at rt. After completion (TLC), the reaction mixture was diluted with EtOAc and washed with water. The organic layer was washed with brine, dried (MgSO_4_), and concentrated *in vacuo* to give crude product that was purified by silica gel chromatography providing 150 mg (54%): ^1^H NMR (300 MHz, CDCl_3_) δ 7.37-7.34 (m, 5H), 5.12 (d, *J* = 3.9 Hz, 2H), 2.80 (t, *J* = 8.1 Hz, 1H), 2.77-2.52 (m, 2H), 2.00 (m, 1H), 1.44 (m, 9H), 1.32 (s, 3H), 0.95 (s, 3H); ESI-MS *m*/*z* [M+Na]^+^ 341.2 (100%).

**Synthesis of (1*S*,3*R*)-3-(Benzyloxycarbonyl)-2,2-dimethylcyclobutanecarboxylic Acid 2,4,6-Trichlorobenzoic Acid Mixed Anhydride**: To a chilled (0 ^0^C) stirred solution of acid **5** (1.5 g, 5.7 mmol) in THF (10 mL) under nitrogen were added DIPEA (2.22 g, 17.1 mmol) and 2,4,6-trichlorobenzoyl chloride (1.35 g, 5.51 mmol) was added and stirred the reaction mixture for about 3 h. After completion of the mixed anhydride formation (∼ 3 h, TLC), the reaction mixture concentrated *in vacuo* and directly used for the next reaction.

## ACKNOWLEDGMENTS

We thank the members of the Freed Laboratory for helpful discussions and critical review of the manuscript. This work was supported by the National Institutes of Health (NIH Grant 1U54AI170791 to A.M.G., T.P., B. G.-P., NMR Core). We acknowledge the support of the National Science Foundation (NSF Grant CHE0959496) for the acquisition of the 850 MHz NMR spectrometer, and NIH 1S10OD025185-01A1 for funding the upgrade of the 600 MHz solution NMR spectrometer at the University of Delaware. Work in the Freed lab is supported by the Intramural Research Program of the Center for Cancer Research, National Cancer Institute, National Institutes of Health and by funding from the NIH Office of AIDS Research. The Freed labroatory acknowledges collaborative interactions with the Pittsburgh Center for HIV Protein Interactions (U54AI170791) and the Behavior of HIV in Viral Environments Center (U54AI170855). The contributions of the NIH authors were made as part of their official duties as NIH federal employees, are in compliance with agency policy requirements, and are considered Works of the United States Government. However, the findings and conclusions presented in this paper are those of the authors and do not necessarily reflect the views of the NIH or the U.S. Department of Health and Human Services.

